# Allelic tuning of chlorophyll biosynthesis remodels photosystem architecture while preserving photosynthesis efficiency in barley

**DOI:** 10.64898/2026.11.29.769992

**Authors:** Andrea Persello, Anna Calabritto, Viola Torricella, David S. Horner, Triinu Arjus, Luca Tadini, Dmitry Yarmolinsky, Stefano Cazzaniga, Luca Dall’Osto, Laura Rossini, Hannes Kollist, Roberta Croce, Mats Hansson, Paolo Pesaresi

## Abstract

Reducing chlorophyll content has been proposed as a strategy to improve light distribution and photosynthetic resource-use efficiency in dense crop canopies. However, the physiological outcome of pale-green traits depends on the genetic lesion underlying chlorophyll reduction. Here, we characterized three viable barley (*Hordeum vulgare*) Chlorina mutants, *clo-160*, *clo-165* and *clo-174*, selected for reduced chlorophyll accumulation and enhanced photosystem II (PSII) photochemical efficiency. Whole-genome sequencing, co-segregation analyses and allelism tests identified two independent alleles of *HvCHLD*, encoding MAGNESIUM-CHELATASE subunit D, and one allele of *HvCRD1*, encoding the aerobic MAGNESIUM-PROTOPORPHYRIN IX MONOMETHYLESTER CYCLASE. *xan-g.clo160* carries a Val365Met substitution in the conserved AAA+ domain of *Hv*CHLD, whereas *xan-g.clo174* is a putative cis-regulatory promoter allele that reduces *HvCHLD* expression. In contrast, *xan-l.clo165* carries a Pro252Leu substitution in the di-iron-binding domain of *Hv*CRD1 and accumulates Mg-protoporphyrin IX and Mg-protoporphyrin IX monomethyl ester, revealing a downstream biosynthetic bottleneck. Despite reduced chlorophyll content, all mutants showed enhanced PSII operating efficiency under high irradiance. Spectroscopic and biochemical analyses revealed remodeling of the photosynthetic apparatus, including reduced PSII antenna size, lower PSI/PSII reaction center ratio, altered excitation energy distribution and modified thylakoid protein composition. Gas-exchange analyses showed that moderate chlorophyll reduction did not severely impair carbon assimilation under light-saturating conditions. Among the alleles analyzed, *xan-g.clo174* combined moderate chlorophyll reduction, enhanced PSII efficiency, limited effects on carbon assimilation and no detectable accumulation of photoreactive tetrapyrrole intermediates. These results reveal substantial plasticity of chloroplast biogenesis and identify allele-specific strategies for optimizing photosynthetic efficiency in cereal crops.

## 2 Introduction

Chlorophylls are the primary pigments responsible for light harvesting in oxygenic photosynthesis. They absorb solar radiation and transfer excitation energy to the reaction centers of photosystems, where photochemical charge separation converts light energy into chemical energy, initiating the photosynthetic electron transport through the chloroplast thylakoid membranes (Grimm 2019). Because both tetrapyrrole intermediates and unbound chlorophylls are highly photoreactive, chlorophyll biosynthesis and chlorophyll incorporation into pigment–protein complexes must be tightly regulated by a multilayered network that coordinates pigment production with light availability, chloroplast development, and photosystem assembly (Wang et al. 2022). The tight regulation of chlorophyll biosynthesis is particularly relevant from an agronomic perspective, as reducing leaf chlorophyll content has emerged as a promising strategy to improve canopy photosynthetic efficiency by increasing light penetration into lower canopy layers, reducing excess light absorption by upper leaves, and decreasing the energetic costs associated with non-photochemical energy dissipation (Melis 2009, Slattery & Ort 2020). Theoretical and modeling studies further predict that pale-green crops could improve radiation-use efficiency, water-use efficiency and nitrogen allocation, particularly under dense planting conditions (Walker et al. 2017, Cutolo et al. 2023).

Chlorophyll biosynthesis begins with the synthesis of 5-aminolevulinic acid (ALA) from glutamyl-tRNA and proceeds through a series of conserved enzymatic reactions leading to the formation of protoporphyrin IX (proto IX), the last common precursor of both chlorophyll and heme (Warren & Scott 1990). At this metabolic branch point, MAGNESIUM-CHELATASE (MgCh) commits the pathway to chlorophyll production by catalyzing the ATP-dependent insertion of Mg^2+^ into the tetrapyrrole ring. MgCh is a heterotrimeric complex composed of the catalytic CHLH (GENOMES UNCOUPLED; GUN5) subunit together with the ATPase CHLI and the regulatory AAA+ protein CHLD (Richter et al. 2023). The product of the reaction catalyzed by MgCh, Mg-protoporphyrin IX (Mg-proto IX), is subsequently methylated by MAGNESIUM-PROTOPORPHYRIN IX METHYLTRANSFERASE (CHLM) to generate Mg-protoporphyrin IX monomethyl ester (Mg-proto IX MME). The latter is then converted into divinyl protochlorophyllide-*a* through the sequential activities of the MAGNESIUM-PROTOPORPHYRIN IX MONOMETHYLESTER CYCLASE complex (MgProtoME) and several downstream enzymes including DIVINYL REDUCTASE (DVR) and PROTOCHLOROPHYLLIDE OXIDOREDUCTASE (POR). The pathway is completed by CHLOROPHYLL SYNTHASE (CHLG), which esterifies chlorophyllide with phytol, followed by the interconversion of chlorophyll-*a* (Chl*a*) and chlorophyll-*b* (Chl*b*) catalyzed by CHLOROPHYLLIDE A OXYGENASE (CAO), thereby establishing the proper pigment composition of the photosynthetic antenna (Li et al. 2025).

At the transcriptional level, light promotes chlorophyll biosynthetic gene expression mainly through the activation of positive regulators such as ELONGATED HYPOCOTYL 5 (HY5; Toledo-Ortiz et al. 2014), GOLDEN-LIKE 1/2 (GLK1/GLK2; Waters & Langdale 2009), GATA NITRATE-INDUCIBLE CARBON METABOLISM-INVOLVED (GNC; Bastakis et al. 2018), and CYTOKININ-INDUCED GATA1/GNC-LIKE (GNL; Chiang et al. 2012). In dark-grown seedlings, most tetrapyrrole biosynthetic genes are repressed through PHYTOCHROME-INTERACTING FACTORS (PIFs), CONSTITUTIVE PHOTOMORPHOGENIC 1 (COP1), and chromatin-remodeling factors to prevent the accumulation of phototoxic intermediates (Li et al. 2025). In parallel, multiple post-translational mechanisms fine-tune chlorophyll biosynthesis by regulating the import, stability, assembly, and activity of tetrapyrrole biosynthetic enzymes. The activity of MgCh is controlled by the ATP-driven assembly of the CHLI–CHLD–CHLH complex and is further stimulated by the porphyrin-binding protein GENOMES UNCOUPLED 4 (GUN4; Davison et al. 2005). Chloroplast protein homeostasis further contributes to tetrapyrrole pathway regulation through the retrograde signaling component GENOMES UNCOUPLED 1 (GUN1). This protein interacts with the chloroplast chaperon cpHSC70 and thereby coordinates the import, maturation and accumulation of several tetrapyrrole biosynthetic enzymes, including GLUTAMYL-TRNA REDUCTASE (GluTR), GLUTR-BINDING PROTEIN (GBP) and the MgProtoME aerobic cyclase subunit COPPER RESPONSE DEFECT 1 (CRD1; also known as CHL27 in *Arabidopsis thaliana*) (Tadini et al. 2016, Wu et al. 2019, Tadini et al. 2020). The flux through the tetrapyrrole pathway is also regulated by the FLUORESCENT IN BLUE LIGHT (FLU)-dependent feedback mechanism operating in darkness, in which FLU associates with GluTR and forms an inhibitory complex together with PORB, PORC, CRD1, GERANYLGERANYL REDUCTASE (GGR), and protochlorophyllide-*a*, thereby suppressing ALA synthesis and preventing the accumulation of phototoxic intermediates (Lee et al. 2007). Downstream of MgCh, the activity and stability of CRD1 depends on the auxiliary factor YCF54, which promotes proper assembly and function of the cyclase complex (Albus et al. 2012). Together, these regulatory mechanisms coordinate chlorophyll biosynthesis with chloroplast biogenesis, photosystem assembly, and plastid-to-nucleus retrograde signaling, ensuring chlorophyll homeostasis while minimizing the accumulation of photoreactive tetrapyrrole intermediates.

Mutants with a reduced photosynthetic antenna, such as the tobacco *cpSRP43* knockdown lines (Kirst et al. 2018) and the barley *hus1* mutant (Rotasperti et al. 2022), maintain near-normal biomass accumulation and grain yield while exhibiting enhanced photosynthetic performance under high irradiance or high-density cultivation. These findings demonstrate that substantial reductions in antenna size can be achieved without compromising crop productivity. In contrast, mutants affecting chlorophyll biosynthesis often exhibit pleiotropic effects that offset the expected physiological advantages. For example, the soybean mutant MinnGold, carrying a missense mutation in *GmCHLI*, accumulates approximately 80% less chlorophyll and exhibits an *≈*26% reduction in biomass under field conditions, indicating that excessive reductions in chlorophyll content can become detrimental to crop performance (Sakowska et al. 2018). Similarly, rice plants with reduced expression of *YGL1* (*OsCHLG*), display increased tissue nitrogen concentration but reduced photosynthetic nitrogen-use efficiency (NUE), owing to impaired carbon assimilation, accumulation of tetrapyrrole intermediates and enhanced photodamage rather than improved nitrogen acquisition (Mao et al. 2024). Recent work in barley further demonstrated that the molecular basis of the pale-green phenotype also determines plant resilience to environmental stresses. The viable *xan-h.chli-1* mutant, carrying a missense mutation in the *HvCHLI* subunit, exhibits enhanced photosystem II (PSII) performance under high irradiance and reduced transpiration under optimal growth conditions, but develops a pronounced cold-sensitive chlorosis that severely compromises photosynthesis and plant survival under winter field conditions (Persello et al. 2024, 2025). In contrast, other barley pale-green mutants, including the *HvCAO* mutant *clo-f2.101*, the *HvCRD1* mutant *clo-111* and the *cpSRP43* mutant *hus1*, do not display this cold-sensitive phenotype, demonstrating that reduced chlorophyll content alone is insufficient to confer cold susceptibility. Rather, *xan-h.chli-1* phenotype is determined by the specific Arg298Lys substitution in *Hv*CHLI, as confirmed by transgenic complementation in Arabidopsis and supported by molecular dynamics simulations showing that this amino acid replacement selectively destabilizes ATP binding at low temperature, thereby reducing MgCh functionality under cold conditions. These findings highlight that the agronomic performance of pale-green crops is not dictated simply by the extent of chlorophyll reduction, or even by the affected enzymatic step, but by the precise molecular nature of the mutation. Thus, successful engineering of pale-green crops requires the identification of alleles carrying specific amino acid substitutions that optimize canopy light distribution and photosynthetic efficiency while avoiding deleterious perturbations in tetrapyrrole metabolism, retrograde signaling, chloroplast development, nitrogen-use efficiency, and productivity.

Here, we characterized three independent barley mutants carrying mutations in two essential enzymes of chlorophyll biosynthesis: the MgCh subunit D (*Hv*CHLD; *Xan-g* locus) and the aerobic cyclase *Hv*CRD1 (*Xan-l* locus). These enzymes were selected because they represent two functionally distinct control points: MgCh is a highly regulated multi-subunit complex that commits tetrapyrrole metabolism to chlorophyll biosynthesis, whereas CRD1 acts downstream as a metabolic checkpoint controlling flux through the later steps of the pathway. By integrating genetic, biochemical, spectroscopic, and physiological analyses on the same genetic background, we assess how partial impairment of these enzymatic steps affects chlorophyll accumulation, photosystem composition, thylakoid organization, photosynthetic performance, and whole-plant carbon assimilation. Our results show that moderate reductions in chlorophyll content promote extensive remodeling of the photosynthetic apparatus while maintaining efficient photosynthetic activity under high irradiance, providing new insight into the functional plasticity of chloroplast biogenesis and identifying valuable genetic resources for developing more resource-efficient cereal crops.

## 3 Materials and methods

### 3.1 Growth conditions

For experiments conducted at the University of Milan (Department of Bioscience), barley (Hordeum vulgare subsp. vulgare) plants were cultivated under controlled greenhouse conditions at 200 µmol photons m^−2^ s^−1^ (PPFD) for 16 h light/8 h dark on acid soil (Vigor plant-growth medium based on Irish and Baltic peats; pH=6.0) supplemented with Osmocote fertilizer. Day/night temperatures were set to 22/16 ◦C with a relative humidity of 30%. Cold stress induction was obtained by growing seedlings for the first 14 days under controlled greenhouse conditions followed by 25 days at 4 ^◦^C (16 h light/8 h dark) at 80 µmol photons m^−2^ s^−1^ as described in Persello et al. (2025).

For spectroscopic analyses performed at the Vrije Universiteit Amsterdam, seeds of *clo-174*, *clo-160*, *clo-165*, and their control cultivar RGT-Planet were incubated at 37 ^◦^C for 72 h and let germinate on wet paper at 20 ^◦^C. Seedlings were sown in soil and grown under constant white light at 120 µmol photons m^−2^ s^−1^ for 16 h light/8 h dark at 22 ^◦^C. All plants were analyzed at 20 days-after-sowing (DAS). For the whole-plant gas-exchange and Li-Cor Li-6800 measurements conducted at the University of Tartu (Institute of Bioengineering), seeds were placed between wet tissue papers and germinated at room temperature, in darkness, for 2-3 days, and transferred on peat:vermiculite:water (4:2:3) growth substrate. Plants were grown at 500 µmol photons m^−2^ s^−1^ (PPFD) for 16 h light/8 h dark. Day/night temperatures were set to 20/18 ^◦^C, with a relative humidity of 60% during the day and 80% during the night. Plants were watered uniformly throughout the experiment and analyzed at 14-17 DAS.

### 3.2 Plant material

The mutant lines used in this study are listed in Table S1. The Chlorina collection comprised 33 homozygous mutant lines of cultivated barley (*Hordeum vulgare subsp. vulgare*), distributed across five distinct genetic backgrounds and generated through azide treatment as described in Jende-Strid (1978) Simpson et al. (1985), Bossmann et al. (1997). Among the mutants analyzed, *clo-111* derived from the cv. Bonus background, *clo-160* derived from the Ca710516 (Triumph x Goldspear) background; *clo-165* from Ca601427 (Triumph x Emir) and *clo-174* from Ca602216 (Nordahl x Triumph). To generate F2 segregating populations for genetic mapping, segregation analyses, and for the establishment of a common genomic background suitable for phenotyping analyses, the selected Chlorina mutants were crossed with the barley cultivar (cv.) RGT-Planet.

### 3.3 Nucleotide and amino acid sequence analysis

Genomic and protein sequences of *HvCHLD* (*HORVU.MOREX.r3.5HG0524250*), *HvCHLI* (*HORVU.MOREX.r3.7HG0738240*), *HvCHLH* (*HORVU.MOREX.r3.2HG0117630*), *HvGUN4* (*HORVU.MOREX.r3.4HG0343310*) and *HvCRD1* (*HORVU.MOREX.r3.3HG0257850*) and relative orthologous genes were obtained from the ENSAMBLE-Plant database ‘MorexV3 pseudomolecules assembly’ (plants.ensembl.org/index.html) and UniProtKB (https://www.uniprot.org/help/uniprotkb). Multiple sequence analyses were performed in R using the ‘msa’ package by ClustalOmega (Bodenhofer et al. 2015). Signal peptides were predicted using https://services.healthtech.dtu.dk/services/TargetP-2.0/. Primer sequences used in this work are listed in Table S1.

### 3.4 Whole genome sequencing analysis and variant calling

The genomic DNA was extracted with a CTAB-based protocol (100 *mM* tris-HCl pH=6; 1,4 *M* NaCl; 2% *w/v* hexadecyltrimethylammonium bromide; 50 *mM* EDTA pH=7; 0.2% *v/v* beta-mercaptoethanol). For *clo-160*, DNA was isolated from a bulk consisting of 10 independently selected mutant plants, while for *clo-165* and *clo-174*, DNA was extracted from bulked samples of 50 wild-type-like and 50 mutant-like F2 individuals derived from crosses with the cultivar RGT-Planet. Sequencing libraries were prepared by MBK (GmbH) and subjected to paired-end sequencing (2 × 150 *bp*), yielding an average genome coverage of approximately 40X for *clo-160* and 80X for *clo-165* and *clo-174*.

Reads were aligned to the ‘MorexV3 pseudomolecules assembly’ reference genome assembly (Mascher et al. 2021). Alignment files were sorted and indexed using Samtools (Danecek et al. 2021), and sequence variants were identified using FreeBayes v1.3.2 (Garrison & Marth 2012). To distinguish induced mutations from naturally occurring polymorphisms, the identified variants were filtered against the barley pan-genome dataset (Jayakodi et al. 2020, 2024). Variants detected in at least two independent barley cultivars were excluded, thereby retaining only candidate mutations likely generated by mutagenesis. Variants in proximity or in the coding regions of cTP-containing genes were considered and analyzed using the Ensembl-vep pipeline (McLaren et al. 2016). For *clo-165* and *clo-174* bulked-segregant analysis was performed by calculating the allele frequency of each filtered variant in both mutant-like and wild-type-like bulks and plotting their distribution along the seven barley chromosomes. Candidate genomic intervals were identified based on the enrichment of mutant alleles in the mutant bulk and the simultaneous occurrence of allele frequencies below 0.5 in the corresponding wild-type bulk.

### 3.5 Pigment analysis

Barley leaf total chlorophyll content in-vivo was measured using the SPAD-500Plus chlorophyll meter (Konica-Minolta; Tokyo; Japan).

Pigments were extracted from both leaves and thylakoid membranes as described by Croce et al. (2002). Absorption spectra were recorded at room temperature using a Cary 4000 UV–Vis spectrophotometer (Varian). For detailed pigment profiling, Absorption spectra were acquired using a Jasco V-550 UV–Vis spectrophotometer and analyzed by spectral deconvolution using purified pigment spectra (Croce et al. 2002, Chazaux et al. 2022). Chlorophyll concentration was determined using the extinction coefficients reported by Porra et al. (1989). Individual chlorophylls and carotenoids were subsequently separated and quantified by reverse-phase HPLC using a C18 column. Pigments were eluted using a gradient of solvent B (4:1 methanol) in solvent A (72:8:3 acetonitrile:methanol:0.1 *M* tris-HCl pH=8.0) as follows: 100% solvent A for 3 *min*, a linear gradient from 0 to 100% solvent B over 8 *min*, 100% solvent B for 9 *min*, and a linear return to 100% solvent A over 5 *min* (D’Inca et al. 2023). The flow rate was maintained at 1.5 *mL min^−1^* throughout the run. Pigments were identified based on their retention times and absorption spectra and quantified using calibration curves generated with high-purity pigment standards (CaroteNature, Switzerland). Tetrapyrrole intermediates were quantified by HPLC coupled to fluorescence detection. Frozen leaf tissue was homogenized in extraction buffer containing 50% acetone, 45% methanol, and 5% NH_4_OH (0.1 *N*). Extracts were analyzed using a Jasco Extrema LC-4000 HPLC system equipped with a fluorescence detector and a C18 reverse-phase column (Synergi Hydro-RP, Phenomenex), following a modified version of the method described by Campoli et al. (2009). Separation was achieved using a gradient of solvent B (90:10 methanol:0.1 *M* ammonium acetate pH=5.2) in solvent A (10:90 methanol:0.1 *M* ammonium acetate pH=5.2):0–100% solvent B over 8 *min* at 1.0 *mL min^−1^,* followed by 19 *min* at 100% solvent B and 1.5 *mL min^−1^,* and a return to 100% solvent A over 2 *min* at 1.0 *mL min^−1^*.

Porphyrins were detected using the following excitation/emission wavelength pairs: 415/596 *nm* for Mg-protoporphyrin IX (Mg-proto IX) and Mg-protoporphyrin IX monomethyl ester (Mg-proto IX MME), 401/632 *nm* for protoporphyrin IX (proto IX), and 450/636 *nm* for both mono- and divinyl-protochlorophyllide (protochlorophyllide-*a*). Compounds were identified and quantified using authentic standards (Frontier Scientific) or, when standards were unavailable, by purification and spectroscopic characterization of chromatographic peaks followed by quantification using published extinction coefficients (Klement et al. 1999, Kopetz et al. 2004, Formighieri et al. 2012).

### 3.6 SDS–PAGE and immunoblot analyses

SDS-PAGE electrophoresis was performed as in Schagger (2006) using a tris-tricine system with a 4% *w/v* stacking and 12% *w/v* resolving gel. Thylakoid membranes were extracted from dark-adapted leaves as previously described (Xu et al. 2015). Thylakoid pellets were resuspended in storage buffer (20 *mM* HEPES pH=7.5; 0.4 *M* sorbitol; 15 *mM* NaCl; 5 *mM* MgCl_2_), frozen in liquid nitrogen, and kept at −80 ^◦^*C* until usage. Samples up to 2 *µg* of chlorophyll were loaded per lane. Following electrophoresis, gels were stained with Coomassie Brilliant Blue or transferred to nitrocellulose membranes for immunoblot analysis. Immunodetection was performed using commercial antibodies obtained from Agrisera: PsbC (AS11 1787), Lhcb1 (AS01 004), Lhcb2 (AS01 003), Lhcb3 (AS01 002), Lhcb4 (AS04 045), Lhcb5 (AS01 009), Lhcb6 (AS01 010), PsbS (AS09 533), PsaA (AS06 172), LhcA1 (AS01 005), LhcA2 (AS01 006), LhcA3 (AS01 007). Relative protein levels were determined using IQTL 11 PRO analysis software.

For the analysis of chlorophyll biosynthesis proteins, total proteins were extracted from leaf tissue in Laemmli buffer 2X (125 *mM* tris-HCl pH=6.8; 4% *w/v* LDS; 20% *v/v* glycerol; 75 *mM* DTT) using a ratio of 10% *g* fresh weight/*mL* of buffer. SDS-PAGE electrophoresis and immunoblot analysis were performed as previously described (Persello et al. 2025). Antibodies were raised against *Hv*CHLI, *Hv*CHLD, *Hv*CHLH and *Hv*CRD1 as previously described (Lake et al. 2004, Bollivar et al. 2014). Antibodies against purified *Hv*GUN4 were raised in rabbits. The recombinant full-length *Hv*GUN4 protein was produced as a His-tagged protein in *Escherichia coli* BL21 (DE3) from plasmid pET15bGun4. Histone H3 was used as a loading control and detected using a commercial antibody (AS10 710).

### 3.7 RNA Extraction, cDNA Synthesis and RT-qPCR Expression Analysis

Total RNA was extracted from barley leaves as described in Verwoerd et al. (1989). For each sample, 1 *µg* of total RNA was retrotranscribed to cDNA using the iScript gDNA Clear cDNA Synthesis Kit (Bio-Rad), following the manufacturer’s procedures. The cDNA obtained was diluted 1:10. The quantitative Real-Time PCR was set in a final volume of 12 *µl* adding 6 *µl* of SYBR master mix (Bio-Rad), 5.2 *µl* of cDNA, and 0.5 *µl* of each primer (10 *mM*). The RT-qPCR run was carried out using a CFX96 Real-Time system (Bio-Rad). The *HvActin7* gene was used as an internal control. Data from three biological and technical replicates were analyzed with the software Bio-Rad CFX Maestro. Primer sequences used in this work are listed in Table S1.

### 3.8 Chlorophyll fluorescence measurement

*In-vivo* chlorophyll fluorescence measurements were performed using either a HandyPEA+ fluorometer (Hansatech Instruments Ltd., UK) or a Dual-PAM-100 fluorometer (Heinz Walz GmbH, Germany), depending on the experiment. The HandyPea+ was used to assess PSII photochemical efficiency in plants grown under controlled conditions.

For detailed fluorescence analyses, measurements were performed with the Dual-PAM-100 using a measuring light at 460 *nm* (3 *µmol photons m^−2^ s^−1^*; PPFD), and chlorophyll fluorescence emission was detected at wavelengths above 700 *nm*. Prior to measurements, leaves were dark-adapted for 1 *h*. The minimum fluorescence yield (F0) was recorded in the dark-adapted state, after which a saturating pulse (635 *nm*, 180 *ms*, 12000 *µmol photons* m^−2^ s^−1^) was applied to determine the maximum fluorescence yield (Fm). Leaves were subsequently illuminated with actinic light (635 nm, 1288 *µmol photons* m^−2^ s^−1^) for 10 *min*, followed by a 10 *min* dark recovery period. During illumination, the steady-state fluorescence yield of the light-adapted sample (F) and the maximum fluorescence yield in the light-adapted state (Fm’) were recorded every 20 *s* by applying saturating pulses.

The maximum quantum efficiency of PSII photochemistry was calculated as Fv/Fm = (Fm-F0)/Fm, where Fv represents variable fluorescence. The effective quantum yield of PSII [Y(II)] was calculated as Y(II) = (Fm’-F)/Fm’. Photochemical quenching coefficients qP and qL were used to estimate the fraction of open PSII reaction centers and were calculated as qP = (Fm’-F)/(Fm’-F0’) and qL = qP*(F0’/F), respectively. The partitioning of absorbed excitation energy among photochemical and non-photochemical processes was assessed by calculating Y(II), Y(NPQ), and Y(NO), which satisfy the relationship Y(II) + Y(NPQ) + Y(NO) = 1. The Y(NPQ), representing regulated energy dissipation through photoprotective mechanisms, was calculated as NPQ = (Fm /Fm’)-1, whereas Y(NO) reflects non-regulated energy losses through fluorescence and constitutive heat dissipation and it was calculated as Y(NO) = F/Fm.

An imaging chlorophyll fluorometer (Imaging PAM; Heinz Walz GmbH, Germany) was used to measure Chl*a* fluorescence and in-vivo imaging in three distinct sections of the second leaf. Plants dark-adapted for 30 *min* were exposed to the blue measuring beam (1 Hz, intensity 3; F0) and a saturating light flash (intensity 10) was used to determine the maximum quantum photosynthetic *yield values [Fv/Fm]. A 5 min exposure to actinic light (90 µmol photons m*^-2^ *s*^-1^*; PPFD) was* applied to calculate the effective quantum yields of PSII [Y(II)].

### 3.9 PSII antenna size and functional PSI/PSII ratio

The functional antenna size of PSII was estimated by analyzing OJIP chlorophyll fluorescence transients following the procedure described by Dinc et al. (2012). Measurements were performed on intact, dark-adapted leaves using a HandyPea+ fluorometer (Hansatech Instruments Ltd, UK). A 1 *s* red light pulse (650 *nm*) was applied at increasing photosynthetic photon flux densities (350, 500, 650, 900, 1200, 1500, 2000, 2500 and 3000 *µmol photons m^−2^ s^−1^*; PPFD) to the same area of the third fully expanded leaf. Measurements were performed on three independent plants per genotype, with a 10-min dark-adaptation period between consecutive measurements. The measured fluorescence was normalized to the photosynthetic photon flux density, and linear regression was performed to determine the slope of the fluorescence intensity as a function of the light intensity at 300 *µs*.

The functional PSI/PSII reaction center ratio and an independent estimate of PSII functional antenna size were determined from electrochromic shift (ECS) measurements using a JTS-10 spectrophotometer (Bio-Logic, France) as previously described (Nicol et al. 2019, Hu et al. 2021). The PSI/PSII reaction center ratio was measured on dark-adapted leaves using a saturating single-turnover flash to induce charge separation. Excitation was provided by a fluorescent dye emitting at approximately 630 *nm* and pumped by a frequency-doubled Nd laser (Minilite II, Continuum, USA; 532 *nm*, 5 *ns* full width at half maximum). ECS signals were detected at 520 *nm* after subtraction of the signal measured at 546 nm (10 *mm* thick Schott glass filter; 10 *nm* FWHM). A 3 *mm* Schott BG39 filter was placed in front of the detector to eliminate interference from actinic light. Functional antenna sizes were determined using continuous red LED illumination (630 *nm*; approximately 150 *µmol photons m^−2^ s^−1^*). To separate PSI- and PSII-derived ECS signals, leaves were infiltrated with a solution containing 200 *µM* 3-(3,4-dichlorophenyl)-1,1-dimethylurea (DCMU) and 1 *mM* hydroxylamine (HA) dissolved in HEPES–sorbitol buffer. Complete inhibition of PSII activity was verified by chlorophyll fluorescence measurements, and only samples displaying Fv/Fm values below 0.2 following DCMU–hydroxylamine treatment were used for subsequent analyses.

### 3.10 Time-correlated single photon counting (TCSPC)

Time-resolved fluorescence measurements were performed on intact barley leaves using a time-correlated single-photon counting (TCSPC) setup as previously described by Chukhutsina et al. (2019). Chlorophyll-*a* was preferentially excited at 664 *nm*. Detached leaves were mounted between two glass plates in a rotating cuvette (10 *cm* diameter, 1 *mm* thickness) that continuously rotated and oscillated laterally during measurements to minimize photodamage and sample heterogeneity. Fluorescence emission was collected in a front-face geometry from the adaxial leaf surface, and fluorescence decay kinetics were recorded at multiple detection wavelengths between 678 and 760 *nm*. To measure fluorescence lifetimes in leaves with closed PSII reaction centers (Fm state), detached leaves were incubated overnight in darkness in 0.3 *M* sucrose supplemented with 200 *µM* DCMU. Sucrose was included to maintain leaf osmotic balance and prevent tissue dehydration during measurements. Immediately before data acquisition, leaves were exposed to strong actinic illumination to ensure complete closure of PSII reaction centers. The effectiveness of the treatment was verified by chlorophyll fluorescence measurements, and only samples displaying Fv/Fm values below 0.1 were included in the analysis.

A reference measurement at 682 *nm* was acquired at both the beginning and the end of each measurement series to verify sample stability throughout the experiment. The laser repetition rate was reduced to 4 *MHz* using a pulse picker (Spectra Physics), and excitation power was adjusted between 8 and 100 *µW* depending on the sample. All measurements were performed at 20 ^◦^*C*. Fluorescence decay traces were analyzed by global fitting using the TRFA Data Processing Package (Scientific Software Technologies center) (Digris et al. 1999). Global analysis was performed according to the methodology described by Van Stokkum et al. (2004), yielding decay-associated spectra and the corresponding fluorescence lifetimes.

### 3.11 Whole-plant gas-exchange

Gas-exchange analyses were performed on plants grown at the University of Tartu as described above. Whole-plant gas exchange was measured using the Jyrkki MAX system (Plant Invent; Kollist et al. 2007). Prior to analysis, four plants of the same genotype were placed in individual measuring chambers and allowed to acclimate for 1–3 *h* to stabilize their metabolic activity. Measurements were performed sequentially under ambient CO_2_ concentration (*≈* 420 *ppm*; Ci) and moderate irradiance (600 *µmol photons m^−2^ s^−1^*; PPFD), under high irradiance (1200 *µmol photons m^−2^ s^−1^*; PPFD), and under high irradiance combined with elevated CO_2_ concentration (*≈* 800 *ppm*; Ci). Net CO_2_ assimilation rate and were recorded under each condition. Instantaneous water-use efficiency (iWUE) was calculated as the ratio between net CO_2_ assimilation rate and stomatal conductance.

To further characterize photosynthetic responses at the leaf level, light-response (A/Q) and CO_2_-response (A/Ci) curves were determined using a LI-6800 portable photosynthesis system (LI-COR Biosciences). Fully expanded leaves were enclosed in a 1 × 3 *cm* leaf chamber and dark-adapted for 20 *min* prior to measurements. Chamber conditions were maintained at 23 ^◦^*C* leaf temperature, 60% relative humidity, and an ambient CO_2_ concentration of 420 *ppm*. Illumination was provided by the integrated LED light source using a red/blue ratio of 90:10. For light-response curves, leaves were exposed to increasing irradiance levels (0, 50, 150, 300, 600, 900, 1200, and 1500 *µmol photons m^−2^ s^−1^;* PPFD). At each light intensity, leaves were allowed to equilibrate for 10–15 *min* before net CO_2_ assimilation rate and stomatal conductance were recorded. The saturating irradiance determined from the light-response curves was subsequently used for CO_2_-response measurements. After stabilization of photosynthetic activity, leaves were exposed to a sequence of increasing CO_2_ concentrations (400, 300, 200, 100, 30, 400, 600, 800, 1000, and 1200 *ppm*; Ci), allowing 45–90 *s* of equilibration at each step before recording gas-exchange parameters. Net CO_2_ assimilation rate and stomatal conductance were used to assess the response of photosynthesis to changes in CO_2_ availability.

## 4 Results

### 4.1 Altered pigment composition is associated with improved PSII performance in Chlorina mutants

The Chlorina (*clo*) collection (**Table S1**) was screened under controlled growth conditions to evaluate leaf chlorophyll (Chl) content and photosynthetic performance, assessed through chlorophyll fluorescence parameters. Based on their reduced leaf chlorophyll content (**Figure 1** and **Figure S1**) combined with enhanced maximum quantum yield (Fv/Fm) and effective quantum yield of PSII [Y(II)] relative to the control cultivar (cv) RGT-Planet (**Figure 2** and **Figure S1**), the *clo-160*, *clo-165*, and *clo-174* lines were selected for further characterization.

**Figure 1:**
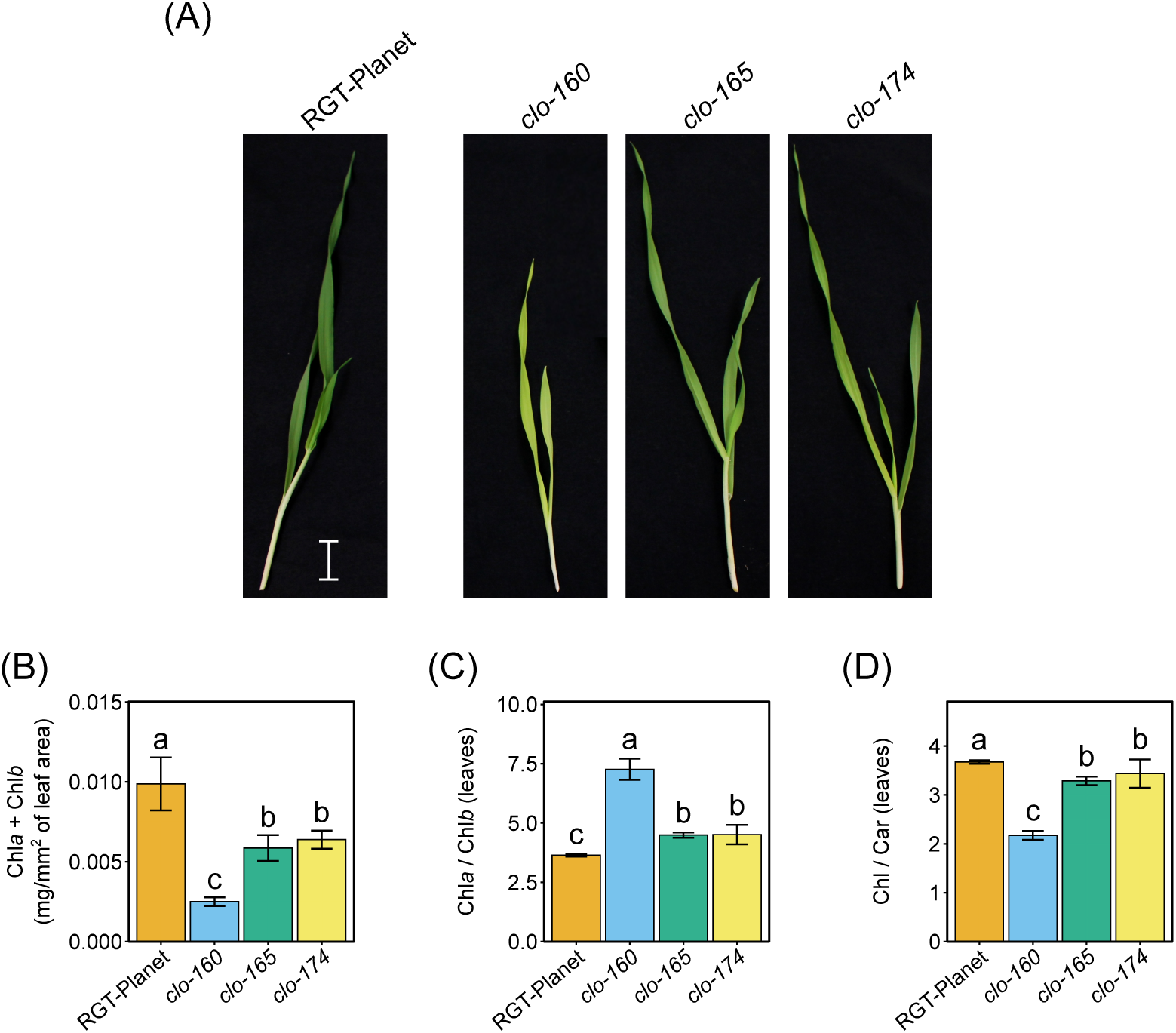
Visible phenotypes and altered pigment composition in Chlorina mutants. **(A)** Representative phenotypes of cv. RGT-Planet, *clo-160*, *clo-165*, and *clo-174* plants grown under controlled conditions and analyzed at 16 days-after-sowing (DAS). Scale bar = 2 *cm*. **(B)** Total chlorophyll content expressed on a leaf area (23-25 *mm*^2^) basis. **(C)** Chlorophyll-*a*/Chlorophyll-*b* (Chl*a*/Chl*b*) ratio determined in pigment extracts from leaves extracts. **(D)** Chlorophyll-to-Carotenoid (Chl/Car) ratio measured in leaf extracts. – Error bars represent the standard deviation of the mean (n=6). Different letters indicate significant differences among genotypes (one-way ANOVA followed by Bonferroni post hoc test, *P<*0.05). **Alt text:** Representative barley plants and bar graphs comparing leaf pigment composition in RGT-Planet and three Chlorina mutants. All mutants show reduced chlorophyll content, with the strongest reduction in *clo-160*. The mutants also display increased chlorophyll a/b ratios and altered chlorophyll-to-carotenoid ratios compared with RGT-Planet.

**Figure 2:**
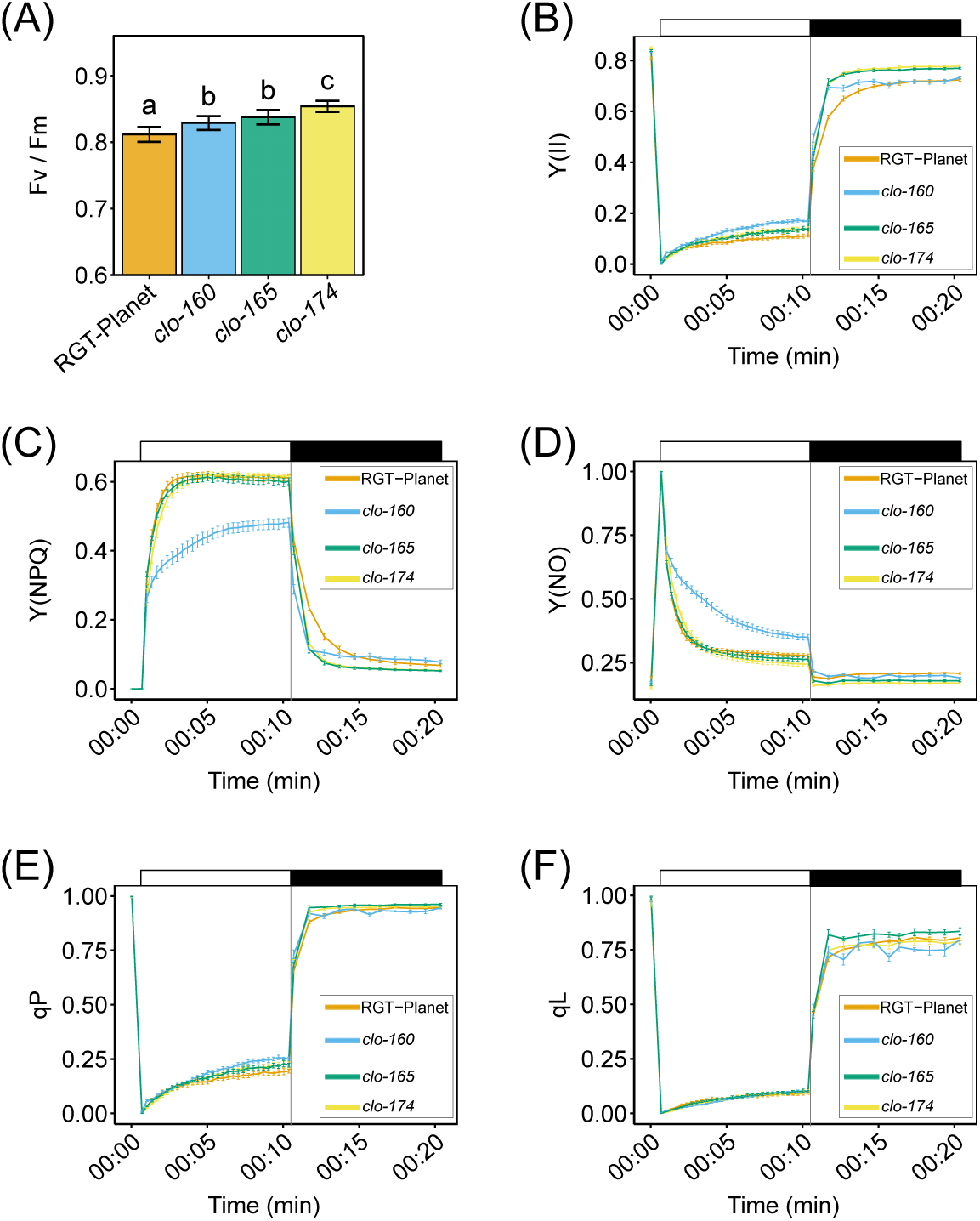
Chlorophyll fluorescence parameters measured during 10 *min* of illumination at 1288 *µmol photons m*^−2^ *s*^−1^ (white bar) followed by 10 *min* of dark recovery (black bar) on control RGT-Planet and Chlorina leaves. (A) Maximum quantum efficiency of PSII photochemistry (Fv/Fm). **(B)** Effective quantum yield of PSII [Y(II)]. **(C)** Regulated non-photochemical energy dissipation [Y(NPQ)]. **(D)** Non-regulated energy dissipation [Y(NO)]. **(E)** Photochemical quenching coefficient (qP). **(F)** Lake-model photochemical quenching coefficient (qL). – Error bars represent the standard deviation of the mean (n=9). Different letters indicate significant differences among genotypes (one-way ANOVA followed by Bonferroni post hoc test, *P*<0.05). **Alt text:** Multi-panel graphs showing PSII fluorescence parameters in RGT-Planet and Chlorina mutants during high-light illumination followed by dark recovery. All mutants display increased PSII operating efficiency, with *clo-160* showing the strongest increase in Y(II), reduced regulated energy dissipation, and higher photochemical quenching compared with the control.

To investigate pigment accumulation in the selected Chlorina lines, chlorophyll and carotenoid contents were quantified in leaf extracts. Mutant-like progeny of crosses between the cv. RGT-Planet and the selected Chlorina mutants were compared with wild-type-like plants originating from the same crosses (hereafter referred to as RGT-Planet; **Figure 1A**). All Chlorina mutants exhibited a marked reduction in chlorophyll content on leaf area basis in respect to RGT-Planet plants (**Figure 1B**). Total chlorophyll content was reduced to approximately 60% of control levels in *clo-165* and *clo-174*, and to about 25% in *clo-160*. The Chl*a*/Chl*b* ratio, measured in pigments extracted from leaves, was significantly higher in *clo-165* and *clo-174* than in RGT-Planet and was further increased in *clo-160* (**Figure 1C**), suggesting alterations in the relative abundance of light-harvesting antenna complexes and reaction centers and/or changes in PSI/PSII stoichiometry. In contrast, the chlorophyll-to-carotenoid ratio (Chl/Car) was significantly lower in all the selected Chlorina lines compared with the control (**Figure 1D**). The reduced chlorophyll phenotype was maintained throughout plant development (**Figure S1**). However, *clo-174* progressively accumulated higher chlorophyll levels at later developmental stages, reaching values comparable to the control in the flag leaf. In contrast, *clo-160* consistently displayed the lowest chlorophyll content, which was associated with reduced biomass accumulation and delayed flowering (Figure S1). The *clo-165* line generally displayed an intermediate phenotype between *clo-160* and *clo-174*.

The altered pigment composition of the selected Chlorina mutants was associated with higher Fv/Fm and Y(II) throughout plant development compared with RGT-Planet (**Figure 2A** and **Figure S1**). To further investigate the functional consequences of these alterations, chlorophyll fluorescence parameters were analyzed during exposure of dark-adapted plants to high actinic light (1288 *µmol photons* m^−2^ s^−1^; PPFD) for 10 *min*, followed by a 10 min dark recovery period. Under steady-state illumination, *clo-160* displayed a significantly higher effective quantum yield of PSII Y(II) and non-regulated energy losses Y(NO) values together with a lower regulated energy dissipation Y(NPQ) compared to RGT-Planet (**Figure 2B-D**). This fluorescence signature is consistent with a lower excitation pressure on PSII, likely resulting from the strongly reduced antenna size associated with the severe chlorophyll deficiency of this mutant. In contrast, *clo-165* and *clo-174* showed a moderate but significant increase in Y(II), accompanied by unchanged Y(NPQ) and reduced Y(NO) relative to the control (**Figure 2B-D**). These results suggested a more efficient utilization of absorbed light energy for photochemistry while maintaining photoprotective capacity, thereby reducing non-regulated energy dissipation. At steady state, all mutants exhibited slightly higher photochemical quenching (qP) values than RGT-Planet, with the largest increase observed in *clo-160* (**Figure 2E**). By contrast, qL values were similar between mutants and the control (**Figure 2F**), suggesting that the fraction of open PSII centers was not substantially affected in the mutants. Overall, these findings indicate that the pale-green phenotype of the Chlorina mutants is associated with improved PSII operating efficiency, particularly under conditions of high light exposure.

### 4.2 Carotenoid and chlorophyll biosynthetic intermediates reveal distinct defects in Chlorina mutants

To further characterize the pigment alterations associated with the Chlorina phenotype, individual carotenoids and chlorophyll biosynthetic intermediates from leaves were quantified by HPLC (**Figure 3**). Lutein, the predominant carotenoid in barley leaves, was significantly reduced in all mutant lines. Similarly, the xanthophylls violaxanthin and neoxanthin accumulated at lower levels than in the RGT-Planet control. In contrast, β-carotene content remained largely unchanged among genotypes, consistent with previous studies on barley and Arabidopsis *chlorina* mutants showing that β-carotene levels are relatively preserved despite substantial reductions in chlorophyll *b* and antenna-associated pigments (Henry et al., 1983; Grumbach, 1985; Dall’Osto et al. 2010). Because *β*-carotene is predominantly associated with photosystem core complexes, whereas lutein, violaxanthin and neoxanthin are mainly bound to light-harvesting complexes, these results further support the hypothesis of a reduced antenna-to-core complex ratio in the Chlorina mutants. The xanthophyll cycle pigments antheraxanthin and zeaxanthin were detected only in trace amounts. While antheraxanthin levels were comparable among genotypes, zeaxanthin was absent from the wild-type and detectable only in the mutant lines. A striking exception was *clo-160*, in which zeaxanthin accumulated to levels comparable to those of lutein. Despite this substantial increase, Y(NPQ) was reduced in *clo-160*, indicating that zeaxanthin availability was not limiting for non-photochemical quenching. Instead, the strongly reduced antenna size of this mutant likely lowers PSII excitation pressure, thereby decreasing the requirement for regulated thermal dissipation. Under these conditions, zeaxanthin may primarily contribute to antioxidant functions rather than to NPQ. Total protochlorophyllide-*a* (including both mono- and divinyl-protochlorophyllide forms) remained comparable among all genotypes (**Figure 3**). Likewise, Mg-proto IX and Mg-proto IX MME accumulated at wild-type levels in *clo-160* and *clo-174* leaves. In contrast, *clo-165* showed a pronounced accumulation of both intermediates, with Mg-proto IX and Mg-proto IX MME increasing approximately threefold and twelvefold, respectively, relative to RGT-Planet. Notably, Mg-proto IX MME accumulated to higher levels than Mg-proto IX, reversing the relative abundance observed in the control. This accumulation pattern is consistent with a partial impairment of the MgProtoME reaction, resulting in the build-up of intermediates upstream of the cyclase step. Conversely, despite the strongly reduced chlorophyll content, *clo-160* and *clo-174* did not accumulate detectable levels of chlorophyll biosynthetic intermediates. This finding suggests that the underlying mutations affect a step of chlorophyll biosynthesis subject to tight metabolic regulation, reducing the overall flux through the pathway without altering the steady-state levels of potentially phototoxic tetrapyrrole intermediates.

**Figure 3:**
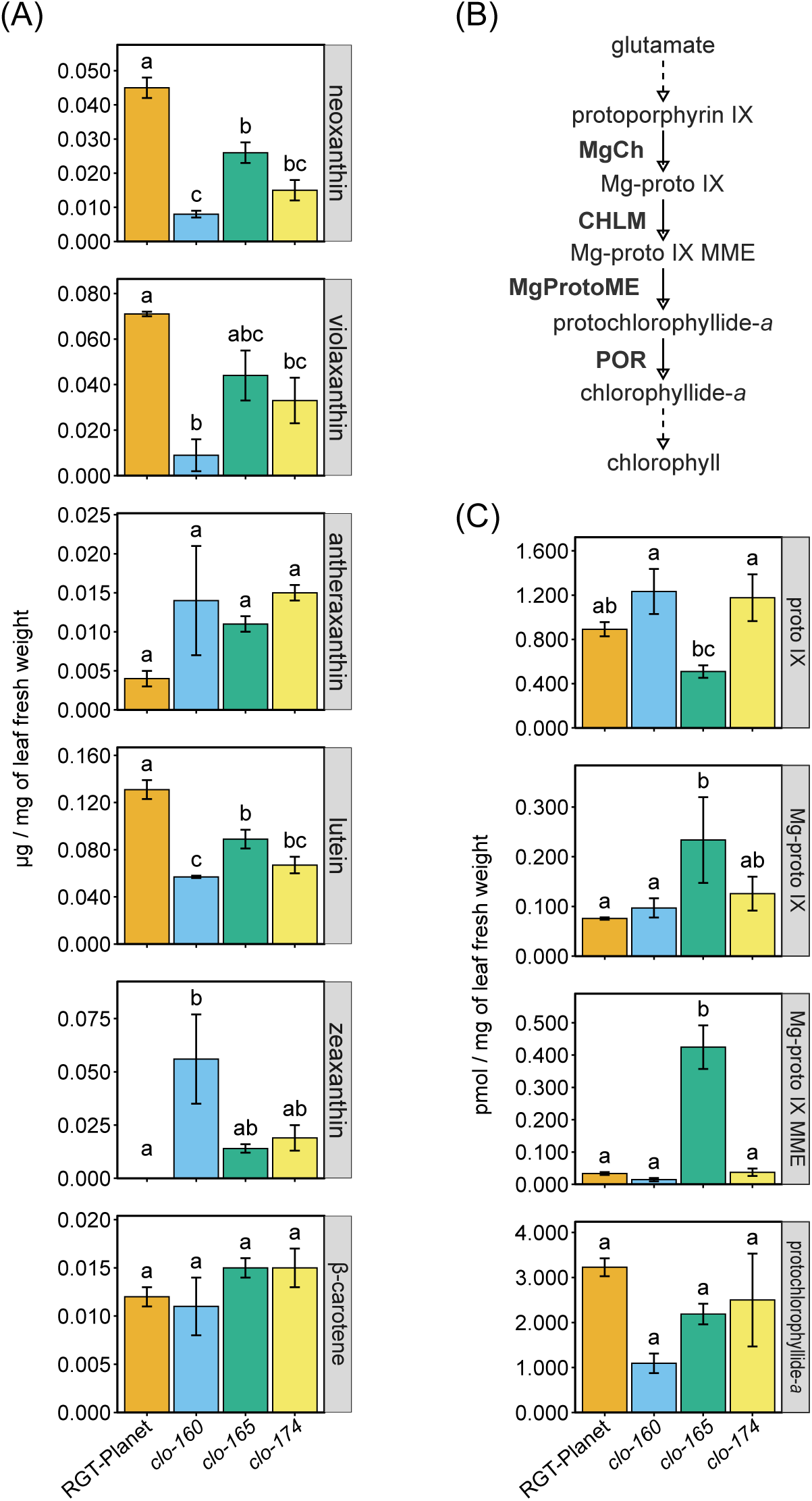
Chlorophyll intermediates and carotenoid content in selected Chlorina mutants. **(A)** Carotenoid content. Individual carotenoids were quantified by HPLC and expressed as *µmol* per *mg* of leaf fresh weight (n=2). **(B)** Schematic view of the tetrapyrrole biosynthetic pathway. The key enzymes MAGNESIUM-CHELATASE complex (MgCh), MAGNESIUM-PROTOPORPHYRIN IX METHYLTRANSFERASE (CHLM), MAGNESIUM-PROTOPORPHYRIN IX MONOMETHYLESTER CYCLASE complex (MgProtoME) and PROTOCHLOROPHYLLIDE REDUCTASE A (PORA) were highlighted in bold. Dashed arrows indicate intermediate steps not shown. **(C)** Intermediates of the chlorophyll biosynthesis. Individual intermediates were quantified by HPLC coupled with a fluorometer and expressed as *pmol* per *mg* of leaf fresh weight (n=3). – Error bars represent the standard deviation of the mean. Different letters indicate significant differences among genotypes (one-way ANOVA followed by Bonferroni post hoc test, *P<*0.05). **Alt text:** Multi-panel figure showing carotenoid content, a schematic of the chlorophyll biosynthetic pathway, and chlorophyll biosynthetic intermediates in RGT-Planet and Chlorina mutants. Carotenoid profiles are altered in all mutants, whereas *clo-165* shows a pronounced accumulation of Mg-protoporphyrin IX and Mg-protoporphyrin IX monomethyl ester.

### 4.3 Distinct alleles of HvCHLD and HvCRD1 underlie the pale-green phenotype

To identify the mutations responsible for the Chlorina phenotype, F2 segregating populations were generated by crossing *clo-160*, *clo-165* and *clo-174* with the elite cultivar RGT-Planet, followed by self-pollination of the F1 generation. All three mutants exhibited a typical monogenic recessive inheritance pattern, with approximately one-quarter of the F2 individuals displaying the pale-green phenotypes described above (82/308 for *clo-160 χ*^2^= 0.2920712; 60/273 for *clo-165* χ^2^= 0.9972527; 97/401 for *clo-174* χ^2^=0.1053616), consistent with segregation of a single recessive locus. Whole-genome sequencing was performed as described in the Materials and Methods section. After alignment to the *H. vulgare* cv. Morex V3 reference genome, sequence variants were identified and filtered against the barley pan-genome dataset Jayakodi et al. (2020, 2024) to remove naturally occurring polymorphisms and retain only variants induced by mutagenesis. Candidate variants were prioritized based on their localization within genes encoding predicted chloroplast-targeted proteins. This analysis identified independent G-to-A single nucleotide polymorphisms (SNPs) in *clo-160* and *clo-174* affecting the *HORVU.MOREX.r3.5HG0524250* gene, which encodes the chloroplast MgCh subunit D (*Hv*CHLD; *Xan-g* locus) (**Figure 4A**). In *clo-160*, the mutation, hereafter designated *xan-g.clo160*, results in a Val365Met substitution within the conserved AAA+ domain of CHLD (**Figure S2**; Farmer et al. 2019). Although this amino acid change would be predicted to have a moderate impact, Val365 is part of the highly conserved ‘RVAK’ motif present across higher plants, green algae and cyanobacteria (Figure S2), suggesting an important functional role. Several previously described mutated barley *xan-g* alleles affecting either the AAA+ domain (*xan-g.65*, *xan-g.37* and *xan-g.44*) or the C-terminal integrin-like domain (*xan-g.45*) result in seedling lethality (Axelsson et al. 2006), indicating that the *xan-g.clo160* allele represents a weaker but functionally relevant lesion.

**Figure 4:**
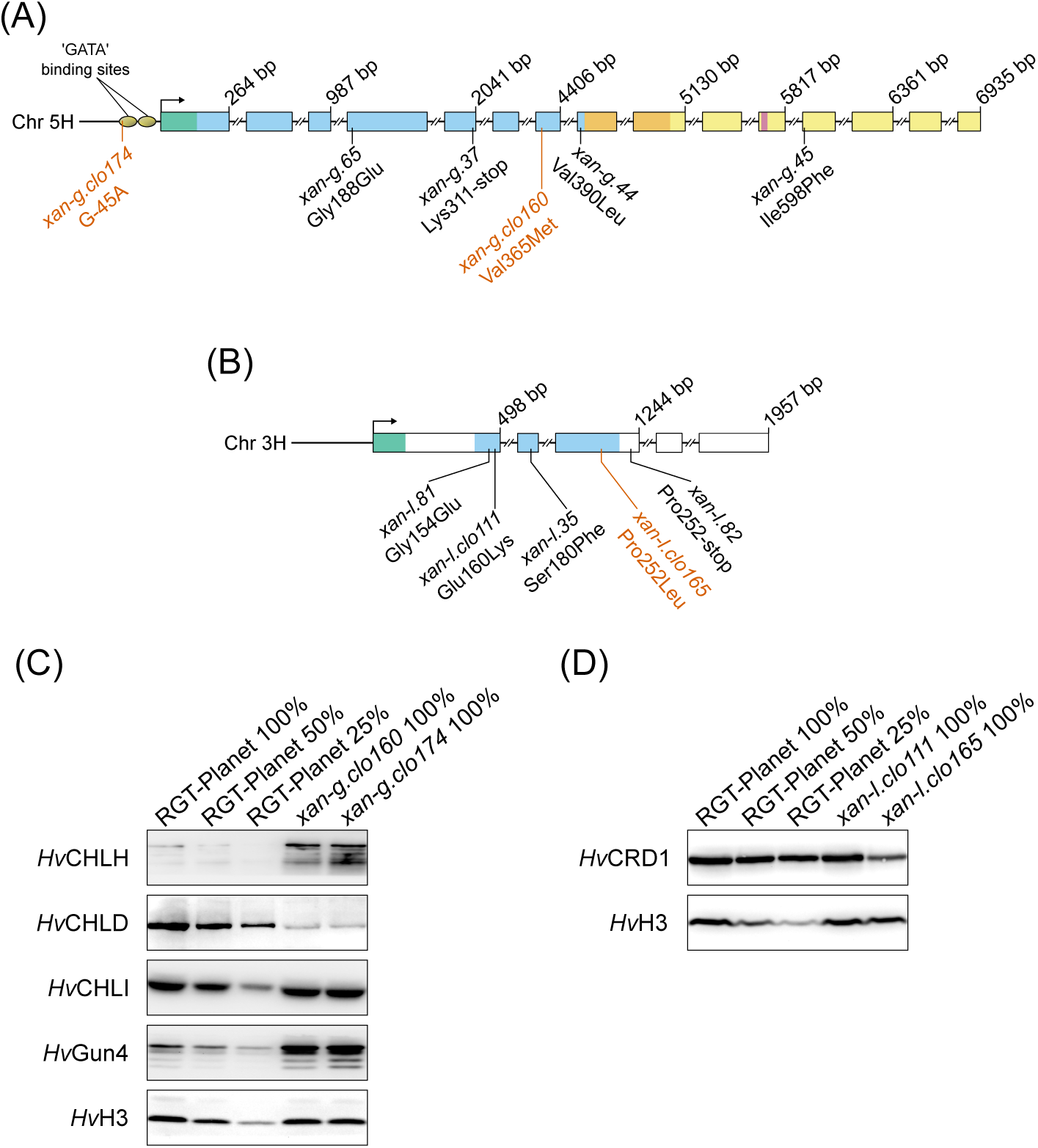
Identification of HvCHLD and HvCRD1 mutations underlying the Chlorina phenotypes. **(A)** Structure of the *HvCHLD* gene (*Xan-g*; *HORVU.MOREX.r3.5HG0524250*) showing the mutations identified in *xan-g.clo160* and *xan-g.clo174* (indicated in orange) together with previously characterized *xan-g* mutant alleles (indicated in black). Conserved protein domains and motifs are indicated with colors as in Figure S2. **(B)** Structure of the *HvCRD1* gene (*Xan-l*; *HORVU.MOREX.r3.3HG0257850*) showing the *xan-l.clo165* mutation (indicated in orange) and previously described *xan-l* mutant alleles (indicated in black). Conserved domains are indicated with colors as in Figure S5. **(C)** Immunoblot analysis of *Hv*CHLD and associated MAGNESIUM-CHELATASE subunits (*Hv*CHLI, *Hv*CHLH, and *Hv*GUN4) in RGT-Planet, *xan-g.clo160*, and *xan-g.clo174*. **(D)** Immunoblot analysis of *Hv*CRD1 accumulation in RGT-Planet, *xan-l.clo111*, and *xan-l.clo165*. – Histone H3 (*Hv*H3) was used as loading control. Representative blots from three independent biological replicates are shown. Serial dilutions of control extracts were included for semi-quantitative comparisons. **Alt text:** Diagrams of the *HvCHLD* and *HvCRD1* genes showing the positions of the newly identified *xan-g.clo160, xan-g.clo174*, and *xan-l.clo165* mutations together with previously known mutant alleles. Immunoblots show reduced *HvCHLD* accumulation in *xan-g.clo160* and *xan-g.clo174* and reduced HvCRD1 accumulation in *xan-l.clo165* compared with control plants.

In contrast, the *clo-174* mutation (hereafter referred to *xan-g.clo174*) was located in the promoter region, 45 *bp* upstream of the *Hv*CHLD translation start codon (**Figure 4A**). The affected sequence overlaps a putative ‘GATA’ transcription factor binding motifs known to control the expression of genes involved in tetrapyrrole biosynthesis in *A. thaliana* (Bastakis et al. 2018) and conserved across species (**Figure S3**). The mutation changes the consensus sequence from ‘NGATAN’ to ‘NAATAN’ and was associated with a strong reduction in *Hv*CHLD transcript accumulation, as determined by quantitative RT-PCR (**Figure S4**). Consistent with these results, immunoblot analyses revealed reduced *Hv*CHLD protein accumulation in both *xan-g.clo160* and *xan-g.clo174* (**Figure 4C** and **Figure S4**) also at later developmental stages when *xan-g.clo174* showed an increase in chlorophyll accumulation. Conversely, the MgCh-associated proteins *Hv*CHLH and *Hv*GUN4 accumulated to higher levels than in RGT-Planet, as previously reported in plants carrying defective Mg-chelatase subunits (Persello et al. 2024).

For *clo-165*, whole-genome sequencing identified a C-to-T SNP in the coding sequence of *HORVU.MOREX.r3.3HG0257850*, encoding *Hv*CRD1 (*Xan-l* locus), the MgProtoME aerobic cyclase subunit responsible for formation of the isocyclic fifth (E) ring during chlorophyll biosynthesis (Figure 4B). The mutation results in a Pro252Leu substitution within the predicted di-iron binding domain of the protein, a region previously affected in several *xan-l* alleles, including *xan-l.81*, *xan-l.35* and *clo-111* (hereafter referred to *xan-l.clo111*) (Figure S5). Whereas *xan-l.clo111* displays a viable pale-green phenotype, *xan-l.81*, *xan-l.35* and *xan-l.82* are seedling lethal (Rzeznicka et al. 2005). Immunoblot analysis revealed reduced *Hv*CRD1 accumulation in *clo-165* (hereafter referred to *xan-l.clo165*) relative to both RGT-Planet and *xan-l.clo111* plants (Figure 4D), indicating that the Pro252Leu substitution primarily affects protein stability and/or folding.

Co-segregation between the candidate mutations and the Chlorina phenotypes was confirmed by PCR amplification and Sanger sequencing of the corresponding genomic regions in wild-type-like and mutant-like F2 individuals. Moreover, to further validate the causal relationship between the identified mutations and the observed phenotypes, allelism tests were performed. Homozygous *xan-g.clo160* (*xan-g.clo160* /*xan-g.clo160*) plants were crossed with heterozygous *Xan-g* /*xan-g.45* plants. As expected for allelic mutations, approximately 50% of the F1 progeny displayed a wild-type phenotype and carried the *Xan-g* /*xan-g.clo160* genotype, whereas the remaining 50% carried the bi-allelic *xan-g.clo160* /*xan-g.45* genotype. These plants exhibited lower chlorophyll content than *xan-g.clo160* (approximately 13% of wild-type levels) and impaired growth, although they remained viable and reached maturity. Notably, PSII photochemical efficiency remained significantly higher than in control seedlings (Figure S6). To investigate the genetic interaction between the two Chlorina *HvCHLD* alleles, homozygous *xan-g.clo174* plants were crossed with homozygous *xan-g.clo160* plants. All F1 progeny carried the *xan-g.clo174* /*xan-g.clo160* genotype and exhibited a pale-green phenotype characterized by approximately 45% of the wild-type chlorophyll content and enhanced Y(II) values (Figure S6). Similarly, homozygous *xan-l.clo165* plants were crossed with the previously characterized *xan-l.clo111* line. The resulting bi-allelic *xan-l.clo165* /*xan-l.clo111* F1 seedlings displayed chlorophyll levels comparable to *xan-l.clo111* (approximately 47% of wild-type content) and Y(II) values exceeding those of both parental lines and RGT-Planet (Figure S7). Collectively, the co-segregation and allelism analyses unequivocally demonstrated that mutations in *HvCHLD* and *HvCRD1* are responsible for the Chlorina phenotypes observed in *xan-g.clo160*, *xan-g.clo174* and *xan-l.clo165*.

### 4.4 Structural and functional remodeling of the photosynthetic apparatus in Chlorina mutants

The identification of mutations affecting key steps of chlorophyll biosynthesis suggested that the enhanced PSII efficiency observed in the selected Chlorina lines could result from modifications in the organization of the photosynthetic apparatus. To investigate the structural basis of the altered fluorescence phenotype, we determined photosystem stoichiometry and antenna size using electrochromic shift (ECS) and chlorophyll fluorescence measurements. The ratio between PSI and PSII reaction centers (PSI/PSII) was estimated by ECS measurements using a saturating single-turnover flash, where the amplitude of the charge-separation signal is proportional to the number of functional reaction centers. To isolate the PSI contribution, leaves were infiltrated with DCMU and HA, and the effectiveness of the treatment was verified by monitoring PSII quantum yield (**Figure S8A**). All three Chlorina mutants exhibited a significantly lower PSI/PSII ratio than the wild type (**Figure 5A**), indicating a relative decrease in PSI abundance.

**Figure 5:**
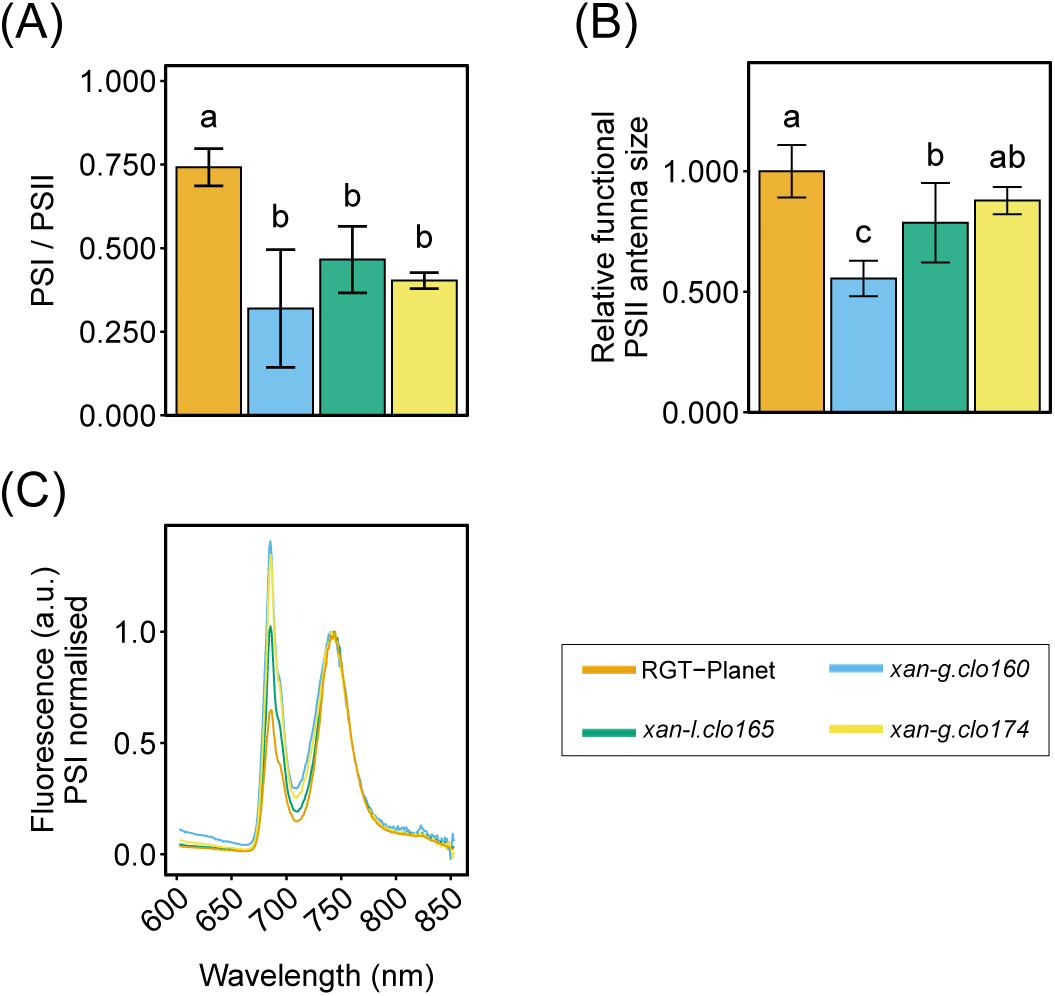
Altered photosystem stoichiometry and antenna size in Chlorina mutants. **(A)** Functional PSI/PSII reaction center ratio determined by electrochromic shift (ECS) measurements. **(B)** Functional PSII antenna size estimated from the slope of the regression shown in Figure S8B. (C) Low-temperature (77 *K*) fluorescence emission spectra of isolated thylakoid membranes normalized to the PSI emission peak. – Error bars represent the standard deviation of the mean (n=5). Different letters indicate significant differences among genotypes (one-way ANOVA followed by Bonferroni post hoc test, *P<*0.05). **Alt text:** Bar graphs and fluorescence spectra comparing photosystem organization in RGT-Planet and Chlorina mutants. All mutants show a reduced PSI-to-PSII reaction-center ratio and reduced functional PSII antenna size, with the strongest antenna reduction in *xan-g.clo160*. Low-temperature fluorescence spectra also indicate altered relative excitation of PSI and PSII.

To quantify the functional antenna size of PSII, OJIP fluorescence transients were measured in dark-adapted leaves exposed to different light intensities. The slope of the normalized fluorescence signal at 300 *µs* as a function of irradiance is proportional to the PSII absorption cross-section and was therefore used as an estimate of antenna size. Both *xan-l.clo165* and *xan-g.clo174* showed a moderate reduction in PSII antenna size (10–20%), whereas *xan-g.clo160* displayed a reduction of approximately 50% (**Figure 5B** and **Figure S8C**), consistent with its markedly elevated Chl*a*/Chl*b* ratio. The thylakoid organization was further investigated by low-temperature (77 K) fluorescence emission spectroscopy (**Figure 5C** and **Figure S8**). Although these spectra do not provide a quantitative estimate of photosystem stoichiometry, the relative amplitudes of the PSI and PSII peaks indicated a decrease in PSI abundance in the three Chlorina mutants, in agreement with the ECS measurements. Notably, no shifts in emission maxima were detected, indicating that the far-red emitting forms of PSI remain present and suggesting that LhcA3- and LhcA4-containing complexes are retained in all mutant backgrounds.

The consequences of these structural changes on energy distribution between PSI and PSII were investigated by in-vivo time-resolved fluorescence measurements. Fluorescence decay kinetics were recorded in leaves with PSII reaction centers maintained in the closed state, allowing the PSI contribution to be resolved because PSI lifetimes are insensitive to the reaction-center redox state, whereas PSII lifetimes increase substantially when the reaction centers are closed. Leaves were excited at 664 nm, within the Chl*a* absorption region, and the resulting datasets were globally analyzed to obtain decay-associated spectra (**Figure S8D**). The integrated area of each decay-associated spectra is proportional to the number of pigments contributing to the corresponding kinetic component and therefore provides information on the relative excitation of PSI and PSII. The data showed that in all mutants there was a relative reduction of PSI vs PSII Chl*a* (664 *nm*) excitation compared to control cv. RGT-Planet, in agreement with a change in PSI/PSII ratio. In all genotypes, the fastest component (6-13 ps) was attributed to excitation energy transfer processes occurring predominantly within PSI. The second component, characterized by a lifetime of 102 ps, was assigned to PSI based on its spectral characteristics and lifetime (**Table 1**). In *xan-g.clo160*, the PSI-associated component exhibited a markedly shorter lifetime (67 ps), indicative of a substantially reduced PSI antenna size. Similarly, PSI lifetimes were reduced in *xan-l.clo165* (81 ps) and *xan-g.clo174* (87 ps) indicating a reduction in the PSI antenna size, although less extensive compared to the *xan-g.clo160* mutant (**Table 1**). Three additional components (386, 1161 and 5005 ps) were associated with PSII. Collectively, these results indicate that all Chlorina mutants possess a smaller PSI antenna system and an altered distribution of excitation energy between the two photosystems.

**Table 1:** Time-resolved fluorescence parameters of PSI and PSII. Average fluorescence lifetimes (τ) and relative contributions of PSI and PSII obtained from global analysis of time-resolved fluorescence decay kinetics measured in leaves with closed PSII reaction centers. Values represent the PSI- and PSII-associated components derived from decay-associated spectra (Figure S8D).

|  | **PSI** |  | **PSII** |  |
|  | t (*ps*) | % | t (*ps*) | % |
|---|---|---|---|---|
| RGT-Planet | 102 | 45 | 1238 | 55 |
| ***xan-g.clo160*** | 67 | 35 | 1401 | 65 |
| ***xan-l.clo165*** | 81 | 34 | 1333 | 66 |
| ***xan-g.clo174*** | 87 | 38 | 1262 | 61 |

To determine whether these functional changes were associated with alterations in thylakoid protein composition, thylakoid membrane proteins were analyzed by SDS-PAGE and immunoblotting. Densitometric analysis of SDS-PAGE gels, normalized to ATP-synthase abundance, revealed a reduced accumulation of PSI core proteins and a relative increase in PSII core proteins in all Chlorina mutants compared with the wild type (**Figure 6**), corroborating the reduced PSI/PSII ratio observed by ECS measurements. Immunoblot analyses provided further insight into the organization of the photosynthetic apparatus (**Figure 6** and **Figure S9**). No significant differences were detected in the accumulation of *Hv*LhcB1, *Hv*LhcB4 or *Hv*LhcB6 relative to *Hv*CP43. In contrast, *Hv*LhcB2 abundance was consistently reduced in all analyzed Chlorina lines, whereas *xan-g.clo160* accumulated significantly higher levels of *Hv*LhcB5 relative to *Hv*CP43. All mutants displayed increased *Hv*PsbS/*Hv*CP43 ratios compared with the control. Consistent with the biochemical and spectroscopic analyses, both *Hv*PsaA/*Hv*CP43 and *Hv*LhcA1/*Hv*PsaA ratios were significantly reduced in the Chlorina mutants, confirming a decrease in PSI abundance and antenna size. Together, these results demonstrated that reduced chlorophyll biosynthesis is accompanied by a coordinated remodeling of thylakoid architecture, characterized by a reduced antenna size of both photosystems accompanied by a reduced PSI/PSII that allowed to maintain a balanced excitation on the two photosystems.

**Figure 6:**
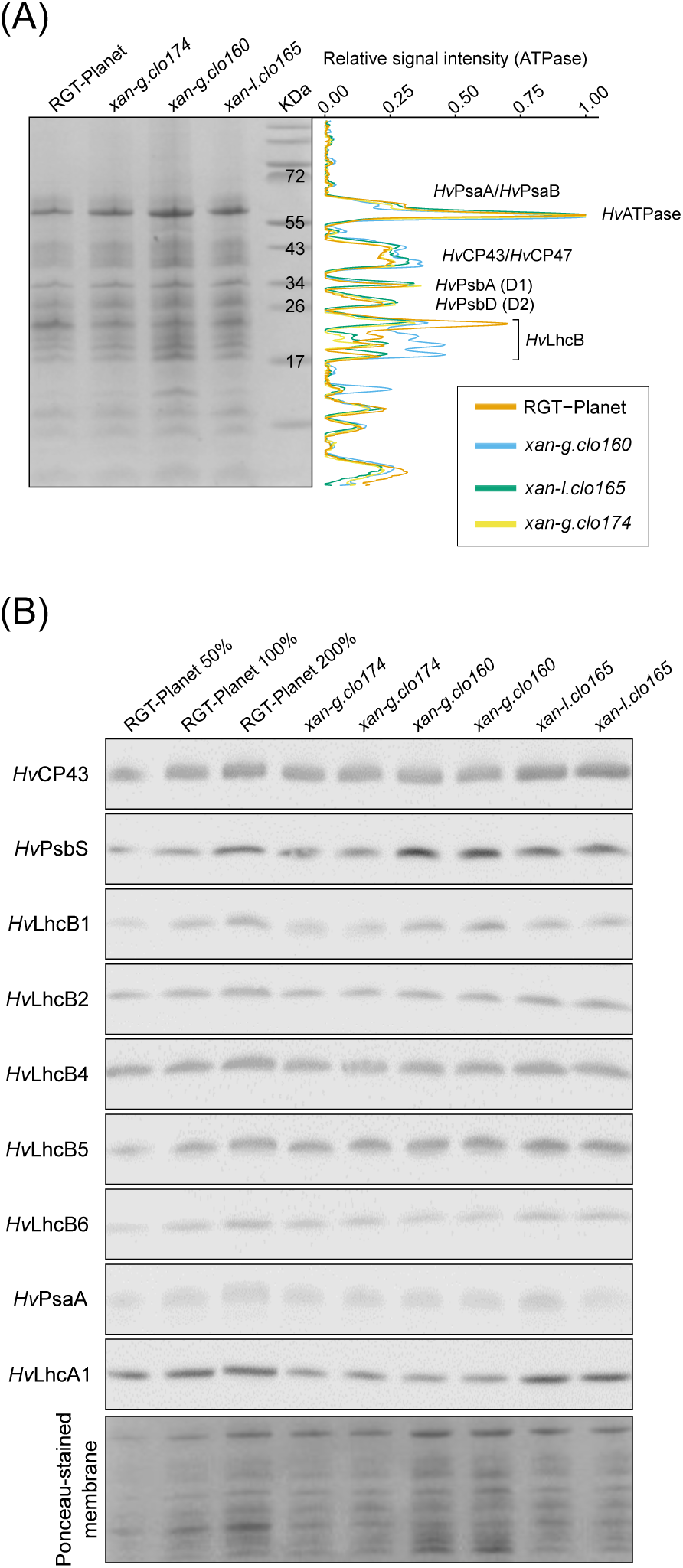
remodeling of thylakoid protein composition in Chlorina mutants. **(A)** SDS-PAGE analysis of thylakoid membrane proteins isolated from RGT-Planet, *xan-g.clo160*, *xan-l.clo165*, and *xan-g.clo174*. Densitometric profiles were normalized to ATP-synthase abundance. **(B)** Immunoblot analysis of representative PSI and PSII core subunits, light-harvesting complex proteins, and photoprotective proteins. Representative blots from three independent biological replicates are shown. Diluted and concentrated (50% and 200%) RGT-Planet protein extracts were included to facilitate protein quantification. A representative Ponceau-stained PVDF membrane is shown as blotting control. **Alt text:** SDS-PAGE and immunoblot analyses of thylakoid proteins from RGT-Planet and Chlorina mutants. The mutants show altered relative abundance of photosystem core, antenna, and photoprotective proteins, including reduced PSI-associated proteins and changes in several LHCII components compared with the control.

### 4.5 Carbon assimilation and gas-exchange responses

To evaluate whether the altered organization of the photosynthetic apparatus affected carbon fixation, gas-exchange analyses were performed at both whole-plant and leaf levels under various irradiance and CO_2_ conditions. Whole-plant measurements were conducted after acclimation to ambient CO_2_ concentration (≈420 *ppm*; Ci) under moderate (600 *µmol photons m*^−2^ *s*^−1^; PPFD) or high irradiance (1200 *µmol photons m*^−2^ *s*^−1^; PPFD), followed by exposure to elevated CO_2_ (≈800 *ppm*; Ci) under high light. Stomatal conductance, net CO_2_ assimilation rate, and instantaneous water-use efficiency (iWUE) were determined using RGT-Planet as reference control (**Figure 7**). Overall, *xan-g.clo160* and *xan-g.clo174* displayed similar physiological responses, characterized by higher stomatal conductance but lower CO_2_ assimilation rates and iWUE compared with the control genotype RGT-Planet. In contrast, *xan-l.clo165* maintained CO_2_ assimilation rates comparable to those of the control and, under the combination of high irradiance and elevated CO_2_, even slightly exceeded those of RGT-Planet (**Figure 7B**). Moreover, *xan-l.clo165* consistently exhibited higher stomatal conductance than RGT-Planet, whereas its iWUE was generally slightly lower than that of the control, particularly under elevated CO_2_ conditions. Statistical analyses are available in **Table S2**.

**Figure 7:**
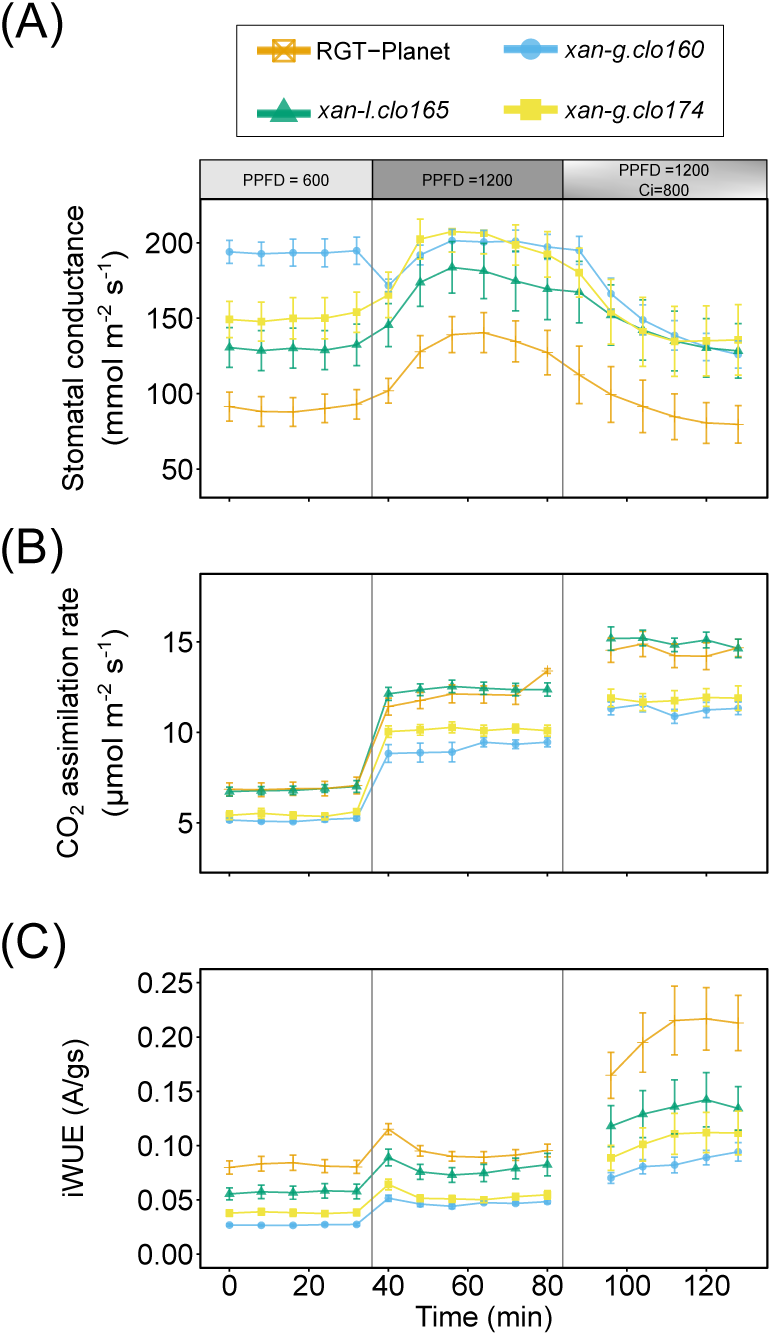
Whole-plant gas-exchange performance of RGT-Planet and Chlorina mutants under different light and CO_2_ conditions. Whole-plant gas-exchange measurements performed under moderate irradiance (600 *µmol photons m*^−2^ *s*^−1^; PPFD), high irradiance (1200 *µmol photons m*^−2^ *s*^−1^; PPFD), and high irradiance combined with elevated CO_2_ concentration (approximately 800 *ppm*; Ci). **(A)** Stomatal conductance. **(B)** Net CO_2_ assimilation rate. **(C)** Instantaneous water-use efficiency (iWUE). – Error bars represent the standard deviation of the mean (n=8). Measurements were performed around midday in two independent experimental runs. **Alt text:** Time-course graphs of whole-plant stomatal conductance, net carbon dioxide assimilation, and instantaneous water-use efficiency in RGT-Planet and Chlorina mutants under moderate light, high light, and high light with elevated carbon dioxide. The mutants differ in stomatal conductance and water-use efficiency, while carbon assimilation is generally maintained, particularly in *xan-l.clo165*.

To further characterize photosynthetic performance at leaf level, light-response and CO_2_-response curves were measured using a LI-6800 gas-exchange system. Under increasing irradiance, *xan-g.clo160* and *xan-g.clo174* consistently exhibited higher stomatal conductance than the control genotypes, whereas *xan-l.clo165* behaved similarly to RGT-Planet (**Figure S10**). Despite these differences, all Chlorina lines maintained CO_2_ assimilation rates comparable to the controls at irradiance above 500 *µmol photons* m^−2^ s^−1^ (PPFD). In contrast, under increasing intercellular CO_2_ concentrations, all mutants showed a reduced capacity to enhance carbon assimilation relative to RGT-Planet. Among the mutant lines, *xan-g.clo174* displayed the highest CO_2_ assimilation rate (**Figure S10**). Taken together, these results indicate that the substantial reduction in chlorophyll content and the remodeling of the photosynthetic apparatus observed in the Chlorina mutants do not necessarily impair photosynthetic carbon assimilation at the leaf level. Indeed, all three lines maintained CO_2_ assimilation rates comparable to the control under light-saturating conditions despite their reduced pigment content and altered photosystem organization. However, all mutants exhibited a reduced responsiveness to increasing intercellular CO_2_ concentrations, suggesting a lower capacity to exploit elevated carbon availability. While *xan-l.clo165* showed the most favorable whole-plant gas-exchange performance, maintaining CO_2_ assimilation rates comparable to or slightly higher than those of RGT-Planet, *xan-g.clo174* exhibited the highest assimilation rates among the mutants in the A/Ci curves.

Overall, these findings indicate that a moderate reduction in chlorophyll content can be achieved without major penalties on plant photosynthetic capacity, supporting the notion that the Chlorina phenotype is associated with a more efficient use of absorbed light rather than with a limitation of carbon fixation.

### 4.6 Performance of Chlorina mutants under abiotic stress conditions

In order to investigate the effects of abiotic stress exposure, Chlorina lines were grown for 14 *days* under greenhouse conditions (22 *C*) followed by 25 *days* at 4 *C* to induce cold stress together with the common control RGT-planet and *xan-l.clo111*, allelic to *xan-l.clo165*. The total leaf chlorophyll content and PSII photosynthetic efficiency were assessed before and after the cold incubation in three distinct sections of the second leaf. As expected under standard conditions (22°C), in all the plants analyzed the chlorophyll accumulation and photosynthetic efficiency [Fv/Fm and Y(II)] followed the chloroplast development gradient present in the monocotyledon leaf blade (Smillie et al. 1978, Pogson et al. 2015), with the lower values associated with the basal leaf section and increasing towards the apical leaf section (**Figure 8**). Under cold conditions, *xan-g.clo174* and the control RGT-planet exhibited similar behaviors, with a general increase in chlorophyll and a reduction in both Fv/Fm and Y(II) especially in the apical leaf section compared to standard conditions, whereas *xan-l.clo111* showed no significant changes in the chlorophyll accumulation (Figure 8B-D). A similar photosynthetic pattern was observed in *xan-l.clo165*, although in this case the leaf chlorophyll content after the cold incubation was lower compared to standard conditions in the basal and middle sections. Conversely, the prolonged cold incubation caused a significant drop in *xan-g.clo160* Y(II) associated with a visible reduction in the leaf tip chlorophyll content (Figure 8). These results indicate that in *xan-g.clo160* the cold exposure affected the older tissues with fully mature chloroplasts more prone to oxidative stress and terminal damage, whereas in *xan-l.clo165* the differentiating chloroplast appeared more susceptible to the lower temperatures.

**Figure 8:**
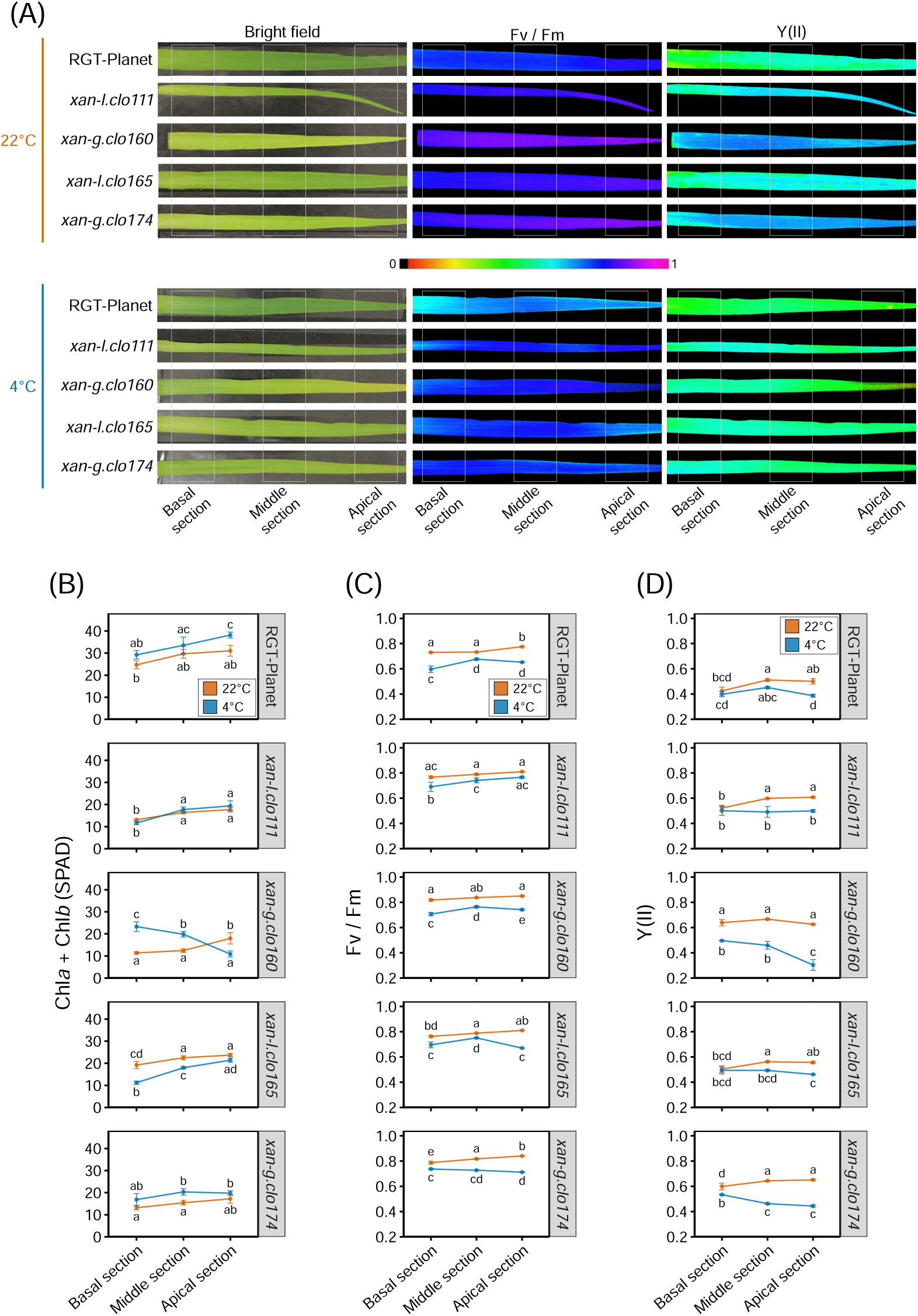
Performance of Chlorina mutants under abiotic stress conditions. Effects of cold-induced stress (14 *days* at 22° *C* followed by 25 *days* at 4° *C*) on the Chlorina mutants second leaves. **(A)** Visible phenotype (Bright field), maximum PSII quantum efficiency after 30 *min* of dark adaptation [Fv/Fm] and PSII yield after 5 *min* under light [Y(II)] of Chlorina lines grown for 14 *days* under greenhouse control conditions (upper panel) and after 25 days at 4° *C* (bottom panel). Fluorescence analyses were performed in-vivo with an imaging chlorophyll fluorometer (Imaging PAM; Heinz Walz GmbH, Germany). **(B)** Total leaf chlorophyll content, estimated with a SPAD-500Plus chlorophyll meter in three distinct leaf sections. **(C)** Maximum PSII quantum efficiency of 30 *min* dark-adapted plants [Fv/Fm] in three distinct leaf sections. **(D)** PSII photosynthetic yield after 5 *min* under light [Y(II)] in three distinct leaf sections. – Error bars represent the standard deviation of the mean (n=4). Different letters indicate significant differences among genotypes (one-way ANOVA followed by Bonferroni post hoc test, *P<*0.05). **Alt text:** Images and graphs showing responses of RGT-Planet and Chlorina mutants to prolonged cold treatment. Chlorophyll fluorescence images illustrate maximum PSII efficiency and PSII operating yield along basal, middle, and apical leaf sections. Cold exposure has limited effects on *xan-g.clo174* and *xan-l.clo111*, whereas *xan-g.clo160* shows reduced PSII performance and chlorophyll loss, particularly in older leaf tissue, and *xan-l.clo165* shows reduced chlorophyll accumulation in younger leaf regions.

## 5 Discussion

By screening the barley Chlorina collection, we identified three viable pale-green mutants, *xan-g.clo160*, *xan-l.clo165*, and *xan-g.clo174* that combine reduced leaf chlorophyll content with enhanced PSII photochemical performance relative to the cv. RGT-Planet used as control (Figure 1 and Figure 2). Genetic and molecular analyses showed that these phenotypes are caused by distinct alleles affecting two chlorophyll biosynthetic enzymes: *xan-g.clo160* and *xan-g.clo174* carry independent mutations in *HvCHLD*, encoding the MgCh subunit D, whereas *xan-l.clo165* carries a missense mutation in *HvCRD1*, encoding the MgProtoME aerobic cyclase subunit (Figure 4). These lines therefore provide a useful system to compare how partial impairment of different chlorophyll biosynthetic steps affects pigment accumulation, photosynthetic apparatus organization, and physiological performance within a common barley genetic background.

### 5.1 The *xan-g.clo160* and *xan-g.clo174* alleles reduce chlorophyll accumulation without causing accumulation of tetrapyrrole intermediates

The *xan-g.clo160* and *xan-g.clo174* allelic variants differ from all previously reported barley *Xan-g* alleles (**Figure 4**; Jensen et al. 1996, Axelsson et al. 2006) because they allow plants to complete their life cycle (**Figure S1**). Specifically, the *xan-g.clo160* allele causes a Val365Met substitution within the highly conserved ‘RVAK’ motif of the AAA+ domain of *Hv*CHLD, reported to contribute to nucleotide-dependent assembly and allosteric regulation of the CHLI–CHLD complex (Axelsson et al. 2006, Adams & Reid 2013, Farmer et al. 2019). Mutagenesis of conserved residues in the CHLD AAA+ domain of *Synechocystis* impairs MgCh activity and alters the response to Mg^2+^ and MgATP^2−^, supporting the notion that this domain is required for efficient chelation and communication within the enzyme complex (Adams & Reid 2013). Moreover, CHLD has been proposed to act as a bridging subunit that couples the ATP-driven CHLI motor to the porphyrin-binding CHLH subunit (Axelsson et al. 2006, Farmer et al. 2019). By contrast, *xan-g.clo174* is best interpreted as a cis-regulatory allele. This mutation is located upstream of the *HvCHLD* translation start codon and alters a putative ‘GATA’ cis-element (**Figure 4** and **Figure S3**). Plant GATA transcription factors recognize promoter elements containing GATA/GATC-like cores through a conserved type-IV zinc-finger DNA-binding domain, and members of the LLM-domain B-GATA family, including *GNC* and *GNL*, have been implicated in the control of chlorophyll biosynthesis and chloroplast biogenesis (Chiang et al. 2012, Behringer & Schwechheimer 2015). In Arabidopsis, *GNC* and *GNL* act downstream of light, cytokinin, nitrate and hormonal signaling pathways, and loss-of-function mutants display reduced chlorophyll accumulation, whereas over-expression promotes greening and chloroplast development (Bastakis et al. 2018). Importantly, genome-wide binding and ChIP-qPCR analyses, in Arabidopsis, have shown that *GNC* and *GNL* associate with promoter regions of genes involved in tetrapyrrole metabolism, including MgCh subunits such as *CHLH*, *CHLD* and *GUN4* (Xu et al. 2017, Bastakis et al. 2018). On this basis, the *xan-g.clo174* substitution is likely to impair the recruitment of GATA-type regulators to the *HvCHLD* promoter. Moreover, *xan-g.clo174* plants progressively recovered chlorophyll levels during later developmental stages, reaching values close to the control in upper leaves, indicating that partial down-regulation of *HvCHLD* expression can reduce chlorophyll content during early growth while preserving sufficient biosynthetic capacity later in development. In contrast, the stronger phenotype of *xan-g.clo160* cannot be explained solely by reduced *Hv*CHLD abundance, as *Hv*CHLD protein levels were comparable in *xan-g.clo160* and *xan-g.clo174* (**Figure S4**). Rather, the *xan-g.clo160* Val365Met substitution likely compromises the activity of the residual *Hv*CHLD protein, resulting in a more severe impairment of MgCh. Despite their reduced chlorophyll accumulation, *xan-g.clo160* and *xan-g.clo174* did not accumulate Mg-proto IX, Mg-proto IX MME, or protochlorophyllide-*a* above wild-type levels (**Figure 3**). This indicates that partial impairment of *Hv*CHLD reduces the overall flux into the chlorophyll branch rather than generating a downstream metabolic bottleneck.

Such behavior is consistent with the tight regulation of tetrapyrrole biosynthesis upstream of the MgCh complex, particularly at the level of ALA synthesis, the rate-limiting entry point of the pathway (Papenbrock et al. 2000, Wang et al. 2022). ALA production is controlled by GluTR and modulated through feedback mechanisms involving FLU, GluTR-binding protein, and additional post-translational regulatory factors, which adjust pathway input to chloroplast developmental status and chlorophyll demand (Kauss et al. 2011, Li et al. 2025). In line with this model, the barley *xan-h.chli-1* mutant, altered in the CHLI subunit and characterized by reduced MgCh activity, displays reduced Mg-proto IX and protochlorophyllide-*a* levels together with reduced ALA synthesis capacity (Persello et al. 2025). Thus, the absence of precursor accumulation in *xan-g.clo160* and *xan-g.clo174* likely reflects feedback restriction of tetrapyrrole production upstream of MgCh, preventing the build-up of photoreactive intermediates, while lowering chlorophyll content.

### 5.2 The *xan-l.clo165* allele identifies a downstream bottleneck in chlorophyll biosynthesis

Compared with previously characterized *Xan-l* alleles (Simpson et al. 1985, Rzeznicka et al. 2005, Stuart et al. 2020), *xan-l.clo165* defines a viable hypomorphic *Hv*CRD1 variant, where the Pro252Leu substitution in the conserved di-iron-binding domain strongly reduces the protein levels (Figure 4). This suggests that *xan-l.clo165* primarily compromises *Hv*CRD1 stability and/or folding rather than completely abolishing cyclase activity. Consistent with a partial impairment of the *Hv*CRD1 step, *xan-l.clo165* leaves accumulate Mg-proto IX and especially Mg-proto IX MME, whose levels increased approximately twelvefold relative to the control (Figure 3). The different accumulation pattern observed in *xan-l.clo165*, compared with the *HvCHLD* mutants, indicates that the MgCh complex and *Hv*CHLM remain active, whereas the subsequent *Hv*CRD1-dependent cyclase reaction is partially impaired, creating a metabolic bottleneck downstream of MgCh and *Hv*CHLM, at the level of Mg-proto IX MME conversion (Rzeznicka et al. 2005, Stuart et al. 2020). Nevertheless, the ability of *xan-l.clo165* to maintain efficient PSII activity even under stressful environmental conditions (Figure 7), such as low temperature, indicates that barley plants can tolerate a partial *Hv*CRD1 limitation.

### 5.3 Chlorophyll reduction is associated with remodeling of the photosynthetic apparatus and improved photosynthetic efficiency

The pigment, spectroscopic and protein analyses indicate that chlorophyll limitation in the *xan-g.clo160*, *xan-l.clo165* and *xan-g.clo174* mutants induces a coordinated remodeling of the photosynthetic apparatus rather than a uniform reduction of all pigment–protein complexes.

The increase in the Chl*a*/Chl*b* ratio and the decrease in the xanthophylls/*β*-carotene ratio point to a specific reduction in the light-harvesting complexes. PSII antenna size measurements show that, for the *xan-l.clo165* and *xan-g.clo174* mutants, the reduction is relatively minor and can be quantified as 10–20%, whereas it is far more pronounced in the *xan-g.clo160* mutant, in which a 50% reduction in PSII antenna size was measured (**Figure 5**). Time-resolved data also show that the PSI antenna size is reduced, again to a greater extent in *xan-g.clo160* than in the other two mutants (Figure S9 and Table 1). Interestingly, the PSI lifetime in *xan-g.clo160* is still 67 ps, which is close to the lifetime of the purified PSI–LHCI complex (Chukhutsina et al. 2020), suggesting that the reduction in antenna mainly affect LHCII. This conclusion is supported by the absence of a blue shift in PSI emission, indicating that *Hv*LhcA3 and *Hv*LhcA4, which bind the red-most pigments, are still present (Morosinotto et al. 2003, Capaldi et al. 2025). In addition, the data show a reduction in the PSI/PSII ratio, which compensates for the larger reduction in PSII antenna size, allowing the mutants to maintain a similar excitation pressure on the two photosystems to that of the control RGT-Planet (**Figure 5**). Similar reductions in the PSI/PSII ratio are consistently observed when the PSII antenna is reduced either physically (Nicol et al. 2019) or functionally (Xu et al. 2020), and in line with previous studies of barley Chlorina and Chl*b*-deficient mutants where reduced antenna size was associated with broader changes in photosystem organization and stoichiometry (Harrison et al. 1993, Stroch et al. 2004, Jia et al. 2016), demonstrating once again the remarkable flexibility of the photosynthetic apparatus. The most striking result is that, while in most mutants with reduced antenna size the PSII Fv/Fm decreases (Lin et al. 2022, Zhao et al. 2026, Badere 2026), suggesting that the reduction in antenna size is accompanied by negative pleiotropic effects, this is not the case here. Instead, as theoretically expected for complexes with a reduced antenna size (Cutolo et al. 2023, Walker et al. 2017), Fv/Fm increases.

One possible negative effect associated with antenna reduction is impaired photoprotection under fluctuating light conditions, with LHCII being the main site of NPQ (Nicol et al. 2026). However, also in this respect, the mutants seem to be equipped to limit this effect. All mutants have a higher relative amount of *Hv*PsbS (**Figure 6**), the main protein responsible for NPQ activation (Li et al. 2000), and all contain zeaxanthin already under normal growth conditions, which, in addition to participating in NPQ, can act as an antioxidant (**Figure 3**; Aziz et al. 2020, Sanlier et al. 2024). For *xan-l.clo165* and *xan-g.clo174*, NPQ levels are very similar to or even slightly higher than those in the control, despite the reduction in antenna size, while for the *xan-g.clo160* mutant, the value is still close to 1 (Figure 2), which is higher than that observed for other mutants with a similar Chl*a*/Chl*b* ratio (Guardini et al. 2025, Nicol et al. 2026).

Overall, the data indicate that partial chlorophyll biosynthetic impairment remodels thylakoid architecture at multiple levels, including antenna size, PSI/PSII stoichiometry, photoprotective components and excitation energy distribution, resulting in an increase of PSII efficiency, which indicates that the observed reduction of the antenna size does not have negative pleiotropic effects on the functionality of PSII. This indicates that the mutants analyzed in this work are able to reduce their chlorophyllcontent while avoiding negative effects and are thus promising candidates for field trials.

### 5.4 Carbon assimilation is largely maintained despite photosystem remodeling

A key question raised by the enhanced PSII photochemical efficiency of mutant lines was whether this improvement translated into increased carbon assimilation. At the leaf level, all lines maintained CO_2_ assimilation rates similar to the control (**Figure 7**). In this respect, the remodeling of the photosynthetic apparatus may compensate for reduced light absorption by lowering excitation pressure and improving PSII operating efficiency. However, the reduced responsiveness to increasing intercellular CO_2_ concentration across all mutant lines suggests that their photosynthetic capacity becomes limited downstream of light harvesting and PSII photochemistry, possibly as a result of reduced carboxylation capacity, restricted ribulose 1,5-bisphosphate (RuBP) regeneration (Gregory et al. 2021), altered ATP/NADPH balance caused by the reduced PSI/PSII ratio (Yamori & Shikanai 2016), mesophyll conductance constraints (Douthe et al. 2011), or source–sink limitations (Paul & Foyer 2001). Nevertheless, the behavior of the individual mutants at whole-plant level highlights allele-specific physiological outcomes. *xan-g.clo160* showed the strongest reduction in whole-plant CO_2_ assimilation and lower iWUE, in agreement with the observed reduction in plant size and biomass accumulation. This indicates that, although the severe pale-green phenotype decreases excitation pressure and improves PSII efficiency, the overall impairment of photosynthetic apparatus organization and plant development limits carbon gain at the whole-plant level. Also in the case of *xan-g.clo174*, increased stomatal conductance and reduced iWUE, together with CO_2_ assimilation, could be observed. In contrast, *xan-l.clo165* showed the most favorable whole-plant gas-exchange profile, maintaining assimilation rates comparable to RGT-Planet and even slightly exceeding the control under high light and elevated CO_2_ (**Figure 7**). The difference between whole-plant and leaf-level measurements is informative rather than contradictory. Leaf-level gas exchange reflects the photosynthetic capacity of a selected leaf under controlled chamber conditions, whereas whole-plant measurements integrate leaf area, developmental rate, canopy architecture, respiration, transpiration and source–sink balance (Long et al. 1996). Therefore, *xan-g.clo174* may retain high intrinsic leaf photosynthetic capacity at increasing CO_2_ concentrations, while *xan-l.clo165* may perform better when photosynthesis is integrated at the whole-plant scale. This distinction is particularly relevant for evaluating pale-green alleles for breeding, because improved PSII efficiency at the leaf level does not necessarily predict whole-plant carbon gain driving improved yield or water-use efficiency.

Overall, this study shows that viable reductions in chlorophyll content can enhance PSII efficiency without severely compromising carbon assimilation, particularly when chlorophyll reduction is moderate. However, the breeding value of pale-green alleles depends on the specific molecular lesion and on the balance between improved light-use efficiency, carbon fixation, water-use efficiency and tetrapyrrole homeostasis. Among the three alleles, *xan-g.clo174* appears the most promising, as it does not alter the *Hv*CHLD amino acid sequence and combines a moderate reduction in leaf chlorophyll content with enhanced PSII efficiency, only limited effects on carbon assimilation and no detectable accumulation of photoreactive tetrapyrrole intermediates. This later aspect is further supported by the absence of obvious stress-related defects under cold growth conditions (Figure 8). *xan-l.clo165* also shows favorable gas-exchange performance; however, despite the absence of detectable defects under high-light, the reduced leaf chlorophyll content after cold incubation, together with the accumulation of Mg-porphyrin intermediates indicates that this allele should be further validated under stressful conditions. By contrast, *xan-g.clo160* is mainly valuable from a mechanistic perspective, because its severe chlorophyll deficiency causes growth and physiological penalties that limit its direct breeding potential. Nevertheless, further evaluation under field conditions and targeted agronomic practices, including high-density sowing and different nitrogen inputs, will be required to evaluate the agronomic value of *xan-g.clo174*.

## 6 Author contributions

Andrea Persello, Viola Torricella, Luca Tadini, Roberta Croce, Mats Hansson, and Paolo Pesaresi conceived and designed the study. Andrea Persello, Viola Torricella, and Anna Calabritto performed the molecular, biochemical, and physiological characterization of the mutant lines. Andrea Persello, Laura Rossini, and David S. Horner carried out whole-genome sequencing analyses and data interpretation. Stefano Cazzaniga and Luca Dall’Osto performed pigment profiling and tetrapyrrole intermediate quantification. Anna Calabritto and Roberta Croce conducted most of the biophysical analyses, whereas Triinu Arjus, Dmitry Yarmolinsky, and Hannes Kollist performed the gas-exchange measurements. All authors contributed to manuscript drafting, provided critical feedback, approved the final version of the manuscript, and agree to be accountable for all aspects of the work. Paolo Pesaresi coordinated the study and wrote the final version of the manuscript. Views and opinions expressed are those of the authors only and do not necessarily reflect those of the European Union or the European Commission; neither the European Union nor the European Commission can be held responsible for them.

## 7 Acknowledgments

The authors gratefully acknowledge CINECA for providing access to high-performance computing resources and technical support through the ISCRA award initiative.

## 8 Supplementary Material

The following supplementary materials are available with this article:

**Figure S1.** Developmental phenotype, chlorophyll content, and PSII performance of *Chlorina* mutants.

**Figure S2.** CHLD multiple protein sequence analysis (MSA).

**Figure S3.** Conservation of the ‘GATA’ binding site across species in *CHLD* promoters.

**Figure S4.** *HvCHLD* gene expression and protein accumulation throughout plant development.

**Figure S5.** CRD1 multiple protein sequence analysis (MSA).

**Figure S6.** Allelism test of *xan-g.clo160* and *xan-g.clo174 HvCHLD* alleles.

**Figure S7.** Allelism test of *xan-l.clo165* and *xan-l.clo111 HvCRD1* alleles.

**Figure S8.** Time-resolved chlorophyll fluorescence analysis of control and *Chlorina* leaves.

**Figure S9.** Quantification of photosynthetic protein accumulation in *Chlorina* mutants.

**Figure S10.** Leaf-level gas-exchange responses measured with the LI-6800 system.

**Table S1.** *Chlorina* collection mutant lines and genetic backgrounds, including primer sequences used in this work.

**Table S2.** Statistical analysis of whole-plant gas-exchange measurements.

## 11 Data availability statement

All data supporting the findings of this study are available within the article and its Supplementary Materials. The raw WGS data were deposited to the NCBI data repository: https://submit.ncbi.nlm.nih.gov/subs/bioproject/ under the bioproject identifier PRJNA1483891 SubmissionID: SUB16293275 (reviewer link https://dataview.ncbi.nlm.nih.gov/object/PRJNA1483891?reviewer=deg77ii0nqh1c66mtiblkind3).

## References

Adams, N. B. & Reid, J. D. (2013), The allosteric role of the AAA+ domain of ChlD protein from the magnesium chelatase of *Synechocystis* species PCC 6803. Journal of Biological Chemistry 288(40), 28727–28732.

Albus, C. A., Salinas, A., Czarnecki, O., Kahlau, S., Rothbart, M., Thiele, W., Lein, W., Bock, R., Grimm, B. & Schottler, M. A. (2012), LCAA, a novel factor required for magnesium protoporphyrin monomethylester cyclase accumulation and feedback control of aminolevulinic acid biosynthesis in tobacco. Plant Physiology 160(4), 1923–1939.

Axelsson, E., Lundqvist, J., Sawicki, A., Nilsson, S., Schroder, I., Al-Karadaghi, S., Willows, R. D. & Hansson, M. (2006), Recessiveness and dominance in barley mutants deficient in Mg-chelatase subunit D, an AAA protein involved in chlorophyll biosynthesis. The Plant Cell 18(12), 3606–3616.

Aziz, E., Batool, R., Akhtar, W., Rehman, S., Shahzad, T., Malik, A., Shariati, M. A., Laishevtcev, A., Plygun, S., Heydari, M. et al. (2020), Xanthophyll: health benefits and therapeutic insights. Life sciences 240, 117104.

Badere, R. S. (2026), Breaking the code of chlorophyll mutants: recent breakthroughs in genetic and molecular studies of higher plants. Plant Gene p. 100591.

Bastakis, E., Hedtke, B., Klermund, C., Grimm, B. & Schwechheimer, C. (2018), LLM-domain B-GATA transcription factors play multifaceted roles in controlling greening in Arabidopsis. The Plant Cell 30(3), 582–599.

Behringer, C. & Schwechheimer, C. (2015), B-GATA transcription factors—insights into their structure, regulation, and role in plant development. Frontiers in Plant Science 6.

Bodenhofer, U., Bonatesta, E., Horejs-Kainrath, C. & Hochreiter, S. (2015), msa: an R package for multiple sequence alignment. Bioinformatics 31(24), 3997–3999.

Bollivar, D., Braumann, I., Berendt, K., Gough, S. P. & Hansson, M. (2014), The Ycf54 protein is part of the membrane component of Mg-protoporphyrin IX monomethyl ester cyclase from barley (*Hordeum vulgare* L.). The FEBS journal 281(10), 2377–2386.

Bossmann, B., Knoetzel, J. & Jansson, S. (1997), Screening of chlorina mutants of barley (*Hordeum vulgare* L.) with antibodies against light-harvesting proteins of PS I and PS II: absence of specific antenna proteins. Photosynthesis Research 52(2), 127–136.

Campoli, C., Caffarri, S., Svensson, J. T., Bassi, R., Stanca, A. M., Cattivelli, L. & Crosatti, C. (2009), Parallel pigment and transcriptomic analysis of four barley albina and xantha mutants reveals the complex network of the chloroplast-dependent metabolism. Plant Molecular Biology 71(1), 173–191.

Capaldi, S., Guardini, Z., Montepietra, D., Pagliuca, V. F., Amelii, A., Betti, E., John, C., Pedraza-Gonzalez, L., Cupellini, L., Mennucci, B. et al. (2025), Structural determinants for red-shifted absorption in higher-plants Photosystem I. New Phytologist 248(5), 2331–2346.

Chazaux, M., Schiphorst, C., Lazzari, G. & Caffarri, S. (2022), Precise estimation of chlorophyll a, b and carotenoid content by deconvolution of the absorption spectrum and new simultaneous equations for Chl determination. The Plant Journal 109(6), 1630–1648.

Chiang, Y.-H., Zubo, Y. O., Tapken, W., Kim, H. J., Lavanway, A. M., Howard, L., Pilon, M., Kieber, J. J. & Schaller, G. E. (2012), Functional characterization of the GATA transcription factors GNC and CGA1 reveals their key role in chloroplast development, growth, and division in Arabidopsis. Plant Physiology 160(1), 332–348.

Chukhutsina, V. U., Holzwarth, A. R. & Croce, R. (2019), Time-resolved fluorescence measurements on leaves: principles and recent developments. Photosynthesis Research 140(3), 355–369.

Chukhutsina, V. U., Liu, X., Xu, P. & Croce, R. (2020), Light-harvesting complex II is an antenna of Photosystem I in dark-adapted plants. Nature Plants 6(7), 860–868.

Croce, R., Canino, G., Ros, F. & Bassi, R. (2002), Chromophore organization in the higher-plant Photosystem II antenna protein CP26. Biochemistry 41(23), 7334–7343.

Cutolo, E. A., Guardini, Z., Dall’Osto, L. & Bassi, R. (2023), A paler shade of green: engineering cellular chlorophyll content to enhance photosynthesis in crowded environments. New Phytologist 239(5), 1567–1583.

Dall’Osto, L., Cazzaniga, S., Havaux, M., Bassi, R. (2010), Enhanced photoprotection by protein-bound vs free xanthophyll pools: a comparative analysis of chlorophyll b and xanthophyll biosynthesis mutants. Molecular Plant 3, 576–593.

Danecek P, Bonfield JK, Liddle J, Marshall J, Ohan V, Pollard MO, Whitwham A, Keane T, McCarthy SA, Davies RM, et al. (2021) Twelve years of SAMtools and BCFtools. Gigascience :10(2).

Davison, P. A., Schubert, H. L., Reid, J. D., Iorg, C. D., Heroux, A., Hill, C. P. & Hunter, C. N. (2005), Structural and biochemical characterization of Gun4 suggests a mechanism for its role in chlorophyll biosynthesis. Biochemistry 44(21), 7603–7612.

Digris, A., Skakoun, V., Novikov, E., Van Hoek, A., Claiborne, A. & Visser, A. (1999), Thermal stability of a flavoprotein assessed from associative analysis of polarized time-resolved fluorescence spectroscopy. European Biophysics Journal 28(6), 526–531.

Dinc, E., Ceppi, M. G., Toth, S. Z., Bottka, S. & Schansker, G. (2012), The chl a fluorescence intensity is remarkably insensitive to changes in the chlorophyll content of the leaf as long as the chl a/b ratio remains unaffected. Biochimica et Biophysica Acta (BBA)-Bioenergetics 1817(5), 770–779.

Douthe, C., Dreyer, E., Epron, D. & Warren, C. R. (2011), Mesophyll conductance to CO₂, assessed from online TDL-AS records of ¹³CO□ discrimination, displays small but significant short-term responses to CO₂ and irradiance in Eucalyptus seedlings. Journal of Experimental Botany 62(15), 5335–5346.

D’Inca, E., Foresti, C., Orduna, L., Amato, A., Vandelle, E., Santiago, A., Botton, A., Cazzaniga, S., Bertini, E., Pezzotti, M. et al. (2023), The transcription factor VviNAC60 regulates senescence- and ripening-related processes in grapevine. Plant Physiology 192(3), 1928–1946.

Farmer, D. A., Brindley, A. A., Hitchcock, A., Jackson, P. J., Johnson, B., Dickman, M. J., Hunter, C. N., Reid, J. D. & Adams, N. B. (2019), The ChlD subunit links the motor and porphyrin binding subunits of magnesium chelatase. Biochemical Journal 476(13), 1875–1887.

Formighieri, C., Ceol, M., Bonente, G., Rochaix, J.-D. & Bassi, R. (2012), Retrograde signaling and photoprotection in a *gun4* mutant of *Chlamydomonas reinhardtii*. Molecular Plant 5(6), 1242–1262.

Garrison, E. & Marth, G. (2012), Haplotype-based variant detection from short-read sequencing. arXiv preprint arXiv:1207.3907.

Gregory, L. M., McClain, A. M., Kramer, D. M., Pardo, J. D., Smith, K. E., Tessmer, O. L., Walker, B. J., Ziccardi, L. G. & Sharkey, T. D. (2021), The triose phosphate utilization limitation of photosynthetic rate: out of global models but important for leaf models. Plant, Cell & Environment 44(10), 3223–3226.

Grimm, B. (2019), Metabolism, structure and function of plant tetrapyrroles: introduction, microbial and eukaryotic chlorophyll synthesis and catabolism. London (UK): Academic Press; 328 p. (Advances in Botanical Research; vol. 90).

Grumbach, K. H. (1985), Pigment and quinone content of two photosynthetic barley mutants. Physiologia Plantarum 63; 265–268

Guardini, Z., Dall’Osto, L., Gomez, R. L., Caferri, R., Joliot, P. & Bassi, R. (2025), Mapping light-harvesting and photoprotection responses in the Photosystem II antenna system of higher plants. Plant Physiology 199(4), kiaf588.

Harrison, M. A., Nemson, J. A. & Melis, A. (1993), Assembly and composition of the chlorophyll a-b light-harvesting complex of barley (*Hordeum vulgare* L.): immunochemical analysis of chlorophyll b-less and chlorophyll b-deficient mutants. Photosynthesis Research 38(2), 141–151.

Henry, L.E.A., Mikkelsen, J.D., Møller, B.L. (1983) Pigment and acyl lipid composition of photosystem I and II vesicles and of photosynthetic mutants in barley. Carlsberg Res Commun.:48(2), 131–148.

Hu, C., Nawrocki, W. J. & Croce, R. (2021), Long-term adaptation of *Arabidopsis thaliana* to far-red light. Plant, Cell & Environment 44(9), 3002–3014.

Jayakodi, M., Lu, Q., Pidon, H., Rabanus-Wallace, M. T., Bayer, M., Lux, T., Guo, Y., Jaegle, B., Badea, A., Bekele, W. et al. (2024), Structural variation in the pangenome of wild and domesticated barley. Nature pp. 1–9.

Jayakodi, M., Padmarasu, S., Haberer, G., Bonthala, V. S., Gundlach, H., Monat, C., Lux, T., Kamal, N., Lang, D., Himmelbach, A. et al. (2020), The barley pan-genome reveals the hidden legacy of mutation breeding. Nature 588(7837), 284–289.

Jende-Strid, B. (1978), Mutation frequencies obtained after sodium azide treatment in different barley varieties. Barley Genetics Newsletter.

Jensen, P. E., Petersen, B. L., Stummann, B. M., Henningsen, K. W., Willows, R. D., Vothknecht, U. C., Kannangara, C. G. & von Wettstein, D. (1996), Structural genes for Mg-chelatase subunits in barley: *Xantha-f, -g* and *-h*. Molecular and General Genetics MGG 250(4), 383–394.

Jia, T., Ito, H. & Tanaka, A. (2016), Simultaneous regulation of antenna size and Photosystem I/II stoichiometry in *Arabidopsis thaliana*, Planta 244(5), 1041–1053.

Kauss, D., Bischof, S., Steiner, S., Apel, K. & Meskauskiene, R. (2011), FLU, a negative feedback regulator of tetrapyrrole biosynthesis, is physically linked to the final steps of the Mg++-branch of this pathway. FEBS Letters 586(3), 211–216.

Kirst, H., Shen, Y., Vamvaka, E., Betterle, N., Xu, D., Warek, U., Strickland, J. A. & Melis, A. (2018), Downregulation of the CpSRP43 gene expression confers a truncated light-harvesting antenna (TLA) and enhances biomass and leaf-to-stem ratio in *Nicotiana tabacum* canopies. Planta 248(1), 139–154.

Klement, H., Helfrich, M., Oster, U., Schoch, S. & Rudiger, W. (1999), Pigment-free NADPH oxidoreductase from *Avena sativa* L.: purification and substrate specificity. European journal of biochemistry 265(3), 862–874.

Kollist, T., Moldau, H., Rasulov, B., Oja, V., Ramma, H., Huve, K., Jaspers, P., Kangasjarvi, J. & Kollist, H. (2007), A novel device detects a rapid ozone-induced transient stomatal closure in intact *Arabidopsis* and its absence in *abi2* mutant. Physiologia plantarum 129(4), 796–803.

Kopetz, K. J., Kolossov, V. L. & Rebeiz, C. A. (2004), Chloroplast biogenesis 89: development of analytical tools for probing the biosynthetic topography of photosynthetic membranes by determination of resonance excitation energy transfer distances separating metabolic tetrapyrrole donors from chlorophyll a acceptors. Analytical biochemistry 329(2), 207–219.

Lake, V., Olsson, U., Willows, R. D. & Hansson, M. (2004), ATPase activity of magnesium chelatase subunit I is required to maintain subunit D in vivo. European journal of biochemistry 271(11), 2182–2188.

Lee, K. P., Kim, C., Landgraf, F. & Apel, K. (2007), EXECUTER1- and EXECUTER2-dependent transfer of stress-related signals from the plastid to the nucleus of Arabidopsis thaliana. Proceedings of the National Academy of Sciences 104(24), 10270–10275.

Li, X.-P., Bjorkman, O., Shih, C., Grossman, A. R., Rosenquist, M., Jansson, S. & Niyogi, K. K. (2000), A pigment-binding protein essential for regulation of photosynthetic light harvesting. Nature 403(6768), 391–395.

Li, Y., Cao, T., Guo, Y., Grimm, B., Li, X., Duanmu, D. & Lin, R. (2025), Regulatory and retrograde signaling networks in the chlorophyll biosynthetic pathway. Journal of Integrative Plant Biology 67(4), 887–911.

Lin, N., Gao, Y., Zhou, Q., Ping, X., Li, J., Liu, L. & Yin, J. (2022), Genetic mapping and physiological analysis of chlorophyll-deficient mutant in Brassica napus L. BMC plant biology 22(1), 244.

Long, S., Farage, P. & Garcia, R. (1996), Measurement of leaf and canopy photosynthetic CO₂ exchange in the field. Journal of Experimental Botany 47(11), 1629–1642.

Mao, L., Song, Q., Li, X., Zheng, H. & Zhu, X. (2024), Would reducing chlorophyll content result in a higher photosynthesis nitrogen use efficiency in crops?, Food and Energy Security 13(4)

Mascher, M., Wicker, T., Jenkins, J., Plott, C., Lux, T., Koh, C. S., Ens, J., Gundlach, H., Boston, L. B., Tulpova, Z. et al. (2021), Long-read sequence assembly: a technical evaluation in barley. The Plant Cell 33(6), 1888–1906.

McLaren, W., Gil, L., Hunt, S. E., Riat, H. S., Ritchie, G. R., Thormann, A., Flicek, P. & Cunningham, F. (2016), The Ensembl Variant Effect Predictor. Genome biology 17, 1–14.

Melis, A. (2009), Solar energy conversion efficiencies in photosynthesis: minimizing the chlorophyll antennae to maximize efficiency. Plant Science 177(4), 272–280.

Morosinotto, T., Breton, J., Bassi, R. & Croce, R. (2003), The nature of a chlorophyll ligand in Lhca proteins determines the far red fluorescence emission typical of Photosystem I. Journal of Biological Chemistry 278(49), 49223–49229.

Nicol, L., Calabritto, A., Yao, H., Mascoli, V., Dall’Osto, L., Bassi, R., van Amerongen, H. & Croce, R. (2026), The quantitative contribution of different Photosystem II compartments to non-photochemical quenching in Arabidopsis., Nature Communications.

Nicol, L., Nawrocki, W. J. & Croce, R. (2019), Disentangling the sites of non-photochemical quenching in vascular plants. Nature Plants 5(11), 1177–1183.

Papenbrock, J., Mock, H.-P., Tanaka, R., Kruse, E. & Grimm, B. (2000), Role of magnesium chelatase activity in the early steps of the tetrapyrrole biosynthetic pathway. Plant physiology 122(4), 1161–1170.

Paul, M. J. & Foyer, C. H. (2001), ‘Sink regulation of photosynthesis’, Journal of Experimental Botany 52(360), 1383–1400.

Persello, A., Tadini, L., Rotasperti, L., Ballabio, F., Tagliani, A., Torricella, V., Jahns, P., Dalal, A., Moshelion, M., Camilloni, C., Rosignoli, S., Hansson, M., Cattivelli, L., Horner, D. S., Rossini, L., Tondelli, A., Salvi, S. & Pesaresi, P. (2024), A missense mutation in the barley *Xan-h* gene encoding the Mg-chelatase subunit I leads to a viable pale green line with reduced daily transpiration rate. Plant Cell Reports 43(10), 246.

Persello, A., Torricella, V., Ballabio, F., Bertaso, C., Rotasperti, L., Jeran, N., Masiero, S., Capra, N. G., Capelli, R., Camilloni, C., Rossini, L., Horner, D. S., Camerlengo, F., Sangiorgi, G., Krieger-Liszkay, A., Petrac, S., Tadini, L., Grimm, B. & Pesaresi, P. (2025), A Mg-chelatase subunit I missense mutant in barley exhibits a cold-sensitive phenotype under field conditions. Physiologia Plantarum 177(4), e70434.

Pogson, B. J., Ganguly, D. & Albrecht-Borth, V. (2015), Insights into chloroplast biogenesis and development. Biochimica et Biophysica Acta (BBA) - Bioenergetics 1847(9), 1017–1024. SI: Chloroplast Biogenesis.

Porra, R. J., Thompson, W. A. & Kriedemann, P. E. (1989), Determination of accurate extinction coefficients and simultaneous equations for assaying chlorophylls a and b extracted with four different solvents: verification of the concentration of chlorophyll standards by atomic absorption spectroscopy. Biochimica et Biophysica Acta (BBA)-Bioenergetics 975(3), 384–394.

Richter, A. S., Nägele, T., Grimm, B., Kaufmann, K., Schroda, M., Leister, D. & Kleine, T. (2023), Retrograde signaling in plants: a critical review focusing on the GUN pathway and beyond. Plant Communications 4(1), 100511. Focus Issue on Chloroplast Biology.

Rotasperti, L., Tadini, L., Chiara, M., Crosatti, C., Guerra, D., Tagliani, A., Forlani, S., Ezquer, I., Horner, D. S., Jahns, P. et al. (2022), The barley mutant happy under the sun 1 (hus1): an additional contribution to pale green crops. Environmental and Experimental Botany 196, 104795.

Rzeznicka, K., Walker, C. J., Westergren, T., Kannangara, C. G., von Wettstein, D., Merchant, S., Gough, S. P. & Hansson, M. (2005), Xantha-l encodes a membrane subunit of the aerobic Mg-protoporphyrin IX monomethyl ester cyclase involved in chlorophyll biosynthesis. Proceedings of the National Academy of Sciences 102(16), 5886–5891.

Sakowska, K., Alberti, G., Genesio, L., Peressotti, A., Delle Vedove, G., Gianelle, D., Colombo, R., Rodeghiero, M., Panigada, C., Juszczak, R., Celesti, M., Rossini, M., Haworth, M., Campbell, B. W., Mevy, J., Vescovo, L., Cendrero-Mateo, M. P., Rascher, U. & Miglietta, F. (2018), Leaf and canopy photosynthesis of a chlorophyll deficient soybean mutant. Plant, Cell and Environment 41(6), 1427–1437.

Sanlier, N., Yildiz, E. & Ozler, E. (2024), An overview on the effects of some carotenoids on health: lutein and zeaxanthin. Current nutrition reports 13(4), 828–844.

Schagger, H. (2006), Tricine-SDS-PAGE. Nature protocols 1(1), 16–22.

Simpson, D. J., Machold, O., Hoyer-Hansen, G. & von Wettstein, D. (1985), Chlorina mutants of barley (*Hordeum vulgare* L.). Carlsberg Research Communications 50(4), 223.

Slattery, R. A. & Ort, D. R. (2020), Perspectives on improving light distribution and light use efficiency in crop canopies. Plant Physiology 185(1), 34–48.

Smillie, R. M., Critchley, C., Bain, J. M. & Nott, R. (1978), Effect of growth temperature on chloroplast structure and activity in barley. Plant Physiology 62(2), 191–196.

Stroch, M., Cajanek, M., Kalina, J. & Spunda, V. (2004), Regulation of the excitation energy utilization in the photosynthetic apparatus of chlorina f2 barley mutant grown under different irradiances. Journal of Photochemistry and Photobiology B: Biology 75(1-2), 41–50.

Stuart, D., Sandstrom, M., Youssef, H. M., Zakhrabekova, S., Jensen, P. E., Bollivar, D. W. & Hansson, M. (2020), Aerobic barley Mg-protoporphyrin IX monomethyl ester cyclase is powered by electrons from ferredoxin. Plants 9(9), 1157.

Tadini, L., Peracchio, C., Trotta, A., Colombo, M., Mancini, I., Jeran, N., Costa, A., Faoro, F., Marsoni, M., Vannini, C., Aro, E.-M. & Pesaresi, P. (2020), GUN1 influences the accumulation of NEP-dependent transcripts and chloroplast protein import in Arabidopsis cotyledons upon perturbation of chloroplast protein homeostasis. The Plant Journal 101(5), 1198–1220.

Tadini, L., Pesaresi, P., Kleine, T., Rossi, F., Guljamow, A., Sommer, F., Mühlhaus, T., Schroda, M., Masiero, S., Pribil, M., Rothbart, M., Hedtke, B., Grimm, B. & Leister, D. (2016), ‘GUN1 controls accumulation of the plastid ribosomal protein S1 at the protein level and interacts with proteins involved in plastid protein homeostasis. Plant Physiology 170(3), 1817–1830.

Toledo-Ortiz, G., Johansson, H., Lee, K. P., Bou-Torrent, J., Stewart, K., Steel, G., Rodríguez-Concepción, M. & Halliday, K. J. (2014), The HY5-PIF regulatory module coordinates light and temperature control of photosynthetic gene transcription. PLoS Genetics 10(6).

Van Stokkum, I. H., Larsen, D. S. & Van Grondelle, R. (2004), Global and target analysis of time-resolved spectra. Biochimica et Biophysica Acta (BBA)-Bioenergetics 1657(2-3), 82–104.

Verwoerd, T. C., Dekker, B. & Hoekema, A. (1989), A small-scale procedure for the rapid isolation of plant RNAs. Nucleic acids research 17(6), 2362.

Walker, B. J., Drewry, D. T., Slattery, R. A., VanLoocke, A., Cho, Y. B. & Ort, D. R. (2017), Chlorophyll can be reduced in crop canopies with little penalty to photosynthesis. Plant Physiology 176(2), 1215–1232.

Wang, P., Ji, S. & Grimm, B. (2022), Post-translational regulation of metabolic checkpoints in plant tetrapyrrole biosynthesis. Journal of Experimental Botany 73(14), 4624–4636.

Warren, M. & Scott, A. (1990), Tetrapyrrole assembly and modification into the ligands of biologically functional cofactors. Trends in Biochemical Sciences 15(12), 486–491.

Waters, M. T. & Langdale, J. A. (2009), The making of a chloroplast. The EMBO Journal 28(19), 2861–2873.

Wu, G.-Z., Meyer, E. H., Richter, A. S., Schuster, M., Ling, Q., Schottler, M. A., Walther, D., Zoschke, R., Grimm, B., Jarvis, R. P. & Bock, R. (2019), Control of retrograde signalling by protein import and cytosolic folding stress. Nature Plants 5(5), 525–538.

Xu, P., Chukhutsina, V. U., Nawrocki, W. J., Schansker, G., Bielczynski, L. W., Lu, Y., Karcher, D., Bock, R. & Croce, R. (2020), Photosynthesis without β-carotene. Elife 9, e58984.

Xu, P., Tian, L., Kloz, M. & Croce, R. (2015), Molecular insights into Zeaxanthin-dependent quenching in higher plants. Scientific reports 5(1), 13679.

Xu, Z., Casaretto, J. A., Bi, Y.-M. & Rothstein, S. J. (2017), Genome-wide binding analysis of AtGNC and AtCGA1 demonstrates their cross-regulation and common and specific functions. Plant Direct 1(4), e00016.

Yamori, W. & Shikanai, T. (2016), Physiological functions of cyclic electron transport around Photosystem I in sustaining photosynthesis and plant growth. Annual review of plant biology 67(1), 81–106.

Zhao, Y., Li, R., Song, Z., Zhang, R., Bai, Y., Fu, W. & Feng, H. (2026), Identification of a pale green mutant *pgm3* in Chinese cabbage (Brassica rapa L. ssp. pekinensis). Horticulturae 12(4), 506.

