## Supplemental Figures for "Allelic tuning of chlorophyll biosynthesis remodels photosystem architecture while preserving photosynthesis efficiency in barley"

September 25, 2026

### Supplementary figure legends

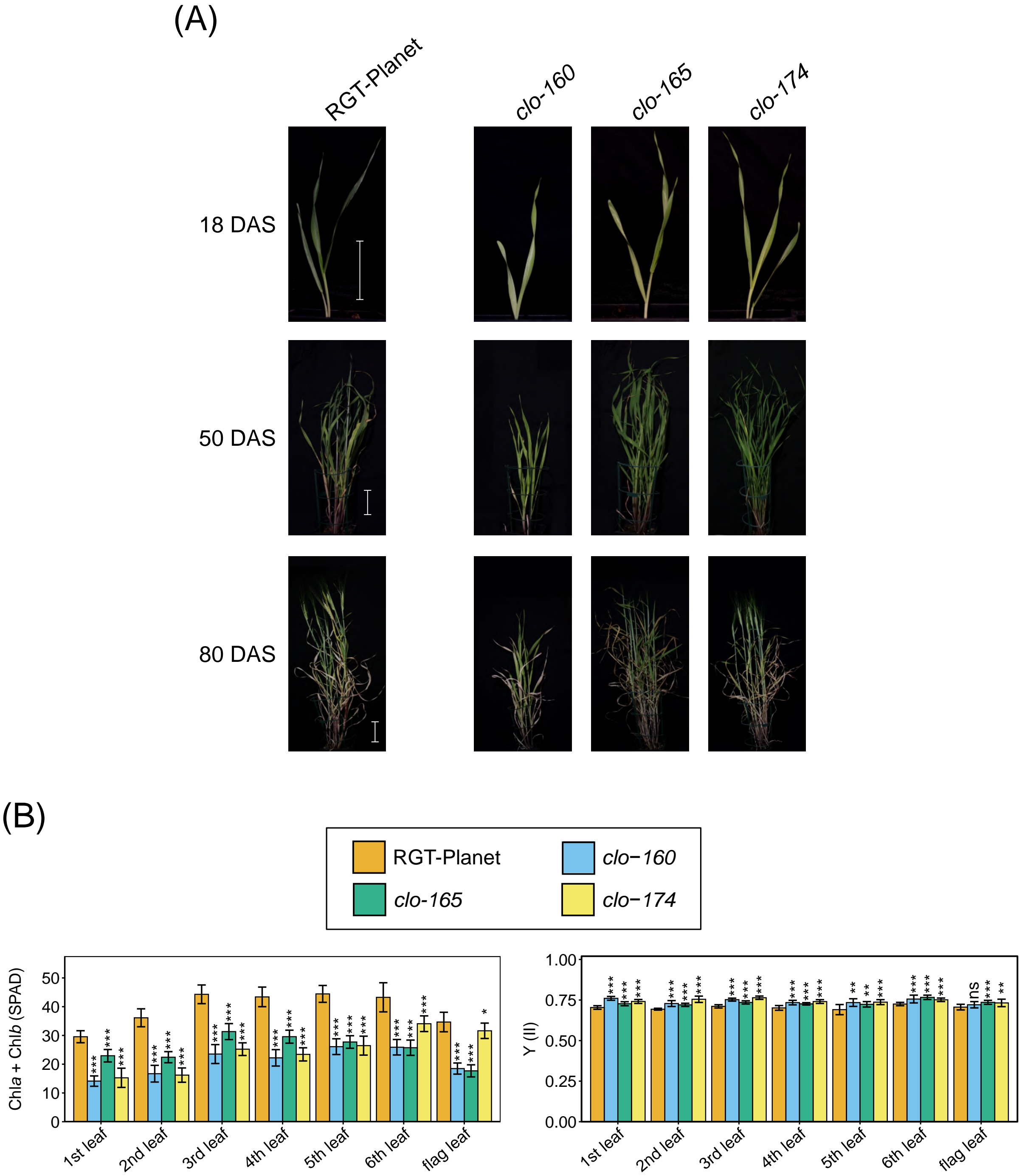



**Figure S1: Developmental phenotype, chlorophyll content, and PSII of Chlorina mutants**. **(A)** Visible phenotype of the control cv. RGT-Planet and the selected Chlorina mutants *clo-160*, *clo-165*, and *clo-174* at 18, 50, and 80 days-after-sowing (DAS). Scale bars = 8 $cm$. **(B)** Total leaf chlorophyll content, estimated with a SPAD-500Plus chlorophyll meter, and light-adapted effective quantum yield of PSII [Y(II)], measured with a HandyPEA+ fluorometer, across successive leaves including the flag leaf. – Error bars represent the standard deviation of the mean (n=10). Asterisks indicate significant differences from RGT-Planet, at the same developmental stage, according to Student's t test (* $P<0.05$; ** $P<0.01$; *** $P<0.001$; ns $P>0.05$).

**Alt text**: Representative images and graphs showing the developmental phenotype, chlorophyll content, and PSII operating efficiency of RGT-Planet and three Chlorina mutants at successive developmental stages. *clo-160* maintains the strongest chlorophyll-deficient phenotype, whereas *clo-174* progressively recovers chlorophyll levels during development, approaching control values in the flag leaf.

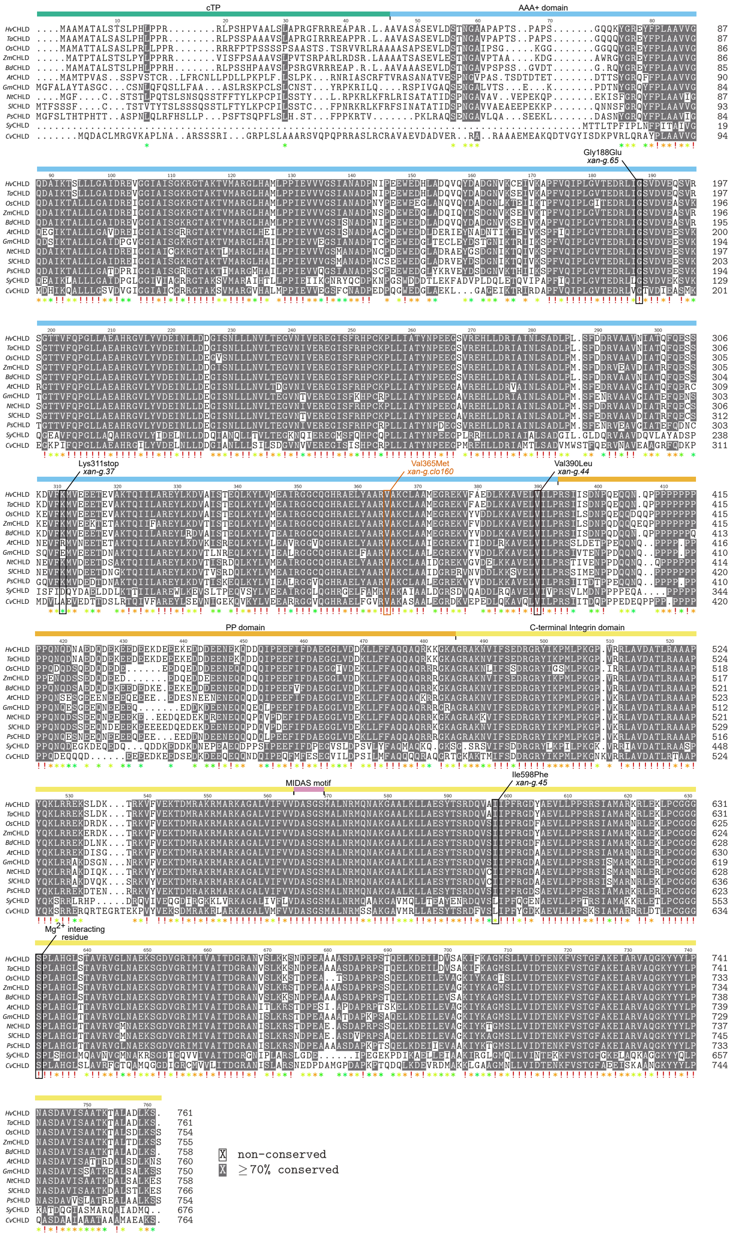


**Figure S2: CHLD multiple protein sequence analysis (MSA):** *Hordeum vulgare subsp. vulgare* [*Hv* - HORVU.MOREX.r3.5HG0524250]; *Triticum aestivum* [*Ta* - A0A3B6LW97 (98.8%) ]; *Oryza sativa subsp. indica* [*Os* - B8AMB8 (86.1%)]; *Zea mais* [*Zm* - A0A1D6GEW7 (88.3%)]; *Brachypodium distachyon* [*Bd* - I1GLS0 (94.2%)]; *Arabidopsis thaliana* [*At* - Q9SJE1 (80.2%)]; *Glycine max* [*Gm* - I1LG65 (80.3%)]; *Nicotiana tabacum* [*Nt* - O24133 (83.4%)]; *Solanum lycopersicum* [*Sl* - A0A3Q7FY87 (83.7%)]; *Pisum sativum* [*Ps* - O22437 (83.1%)]; *Synechocystis sp. (strain PCC 6803 / Kazusa)* [*Sy* - P72772 (58.6%)]; *Chlorella vulgaris* [*Cv* - A0A9D4Z2G4 (65.8%)]. The sequence identity percentage between each protein and *Hv*CHLD is indicated. The *xan-g.clo160* identified substitution (Val365Met) is indicated in orange, while the previously identified mutants *xan-g.65*, *xan-g.37*, *xan-g.44* and *xan-g.45* are highlighted in black. Domains and motifs were annotated on the barley CHLD sequence according to Farmer et al. (2019) and Axelsson et al. (2006): AAA+ domain (light blue); acidic polyproline region (PP domain; brown); C-terminal integrin domain (MIDAS motif; yellow) and metal ion-dependent adhesion site (MIDAS motif; pink). The signal peptide (cTP; green) was predicted using TargetP2.0. Protein IDs were obtained from Ensembl Plants for barley and from UniProtKB for the other species. Residues conserved in $\geq$70% of the aligned sequences are shaded in grey.

**Alt text**: Multiple sequence alignment of CHLD proteins from barley and representative plant, algal, and cyanobacterial species. The *xan-g.clo160* Val365Met substitution lies within the highly conserved AAA+ domain and is highlighted together with previously characterized barley *xan-g* mutations and conserved CHLD functional domains.

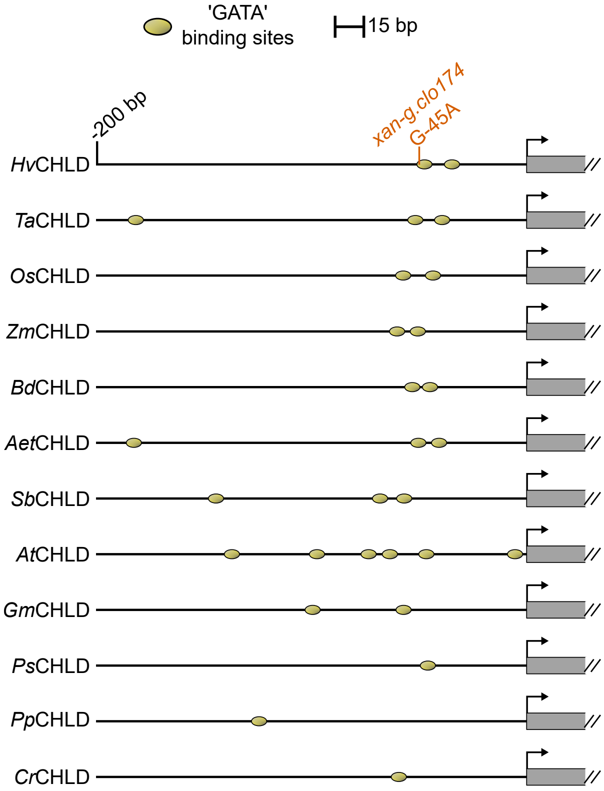


**Figure S3: Conservation of 'GATA' binding site across species in *CHLD* promoters**. Location of 'GATA' binding sites in the region 200 $bp$ up-stream of the *CHLD* start codon of *Hordeum vulgare subsp. vulgare* [*Hv* - HORVU.MOREX.r3.3HG0257850]; *Triticum aestivum* [*Ta* - TraesCS5D02G478900]; *Oryza sativa subsp. japonica* [*Os* - Os03g0811100]; *Zea mais* [*Zm* - Zm00001eb212250]; *Brachypodium distachyon* [*Bd* - BRADI_1g04300v3]; *Aegilops tauschii* [*Aet* - AET5Gv21081500]; *Sorghum bicolor* [*Sb* - SORBI_3001G041800];*Arabidopsis thaliana* [*At* - AT1G08520]; *Glycine max* [*Gm* - GLYMA_11G016000]; *Pisum sativum* [*Ps* - Psat0s3604g0040]; *Physcomitrium patens* [*Pp* - Pp3c15_25050]; *Chlamydomonas reinhardtii* [*Cr* - CHLRE_05g242000v5]. The *xan-g.clo174* identified transversion (G-45A) is highlighted in orange.

**Alt text**: Alignment of *CHLD* promoter sequences from barley and representative plant species showing conserved putative GATA transcription-factor binding sites upstream of the translation start codon. The *xan-g.clo174* G-to-A substitution at position -45 disrupts one of these conserved GATA-related motifs.

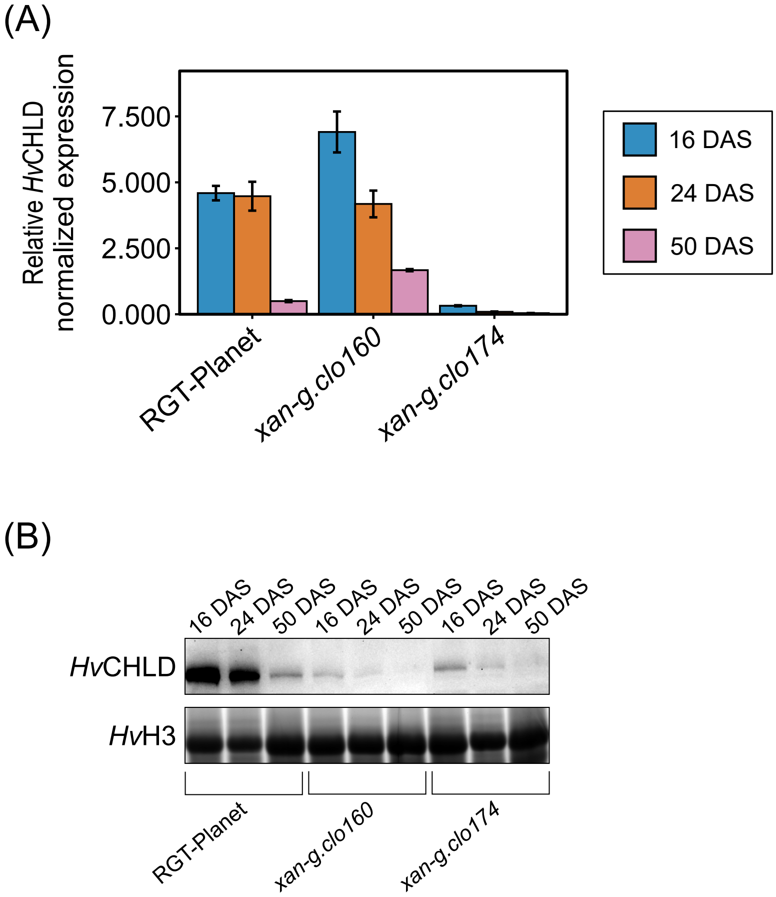



**Figure S4: *HvCHLD* gene expression and protein accumulation throughout plant development**. **(A)** Differential *HvCHLD* gene expression analysis performed on *xan-g.clo160*, *xan-g.clo174* and RGT-Planet leaves at 16, 24 and 50 days-after-sowing (DAS). A representative qRT-PCR analysis from three independent biological replicates is shown. **(B)** Immunoblot analysis of *Hv*CHLD accumulation in *xan-g.clo160*, *xan-g.clo174* and RGT-Planet at 16, 24 and 50 DAS. Histone H3 (*Hv*H3) was used as loading control. Representative blots from three independent biological replicates are shown.

**Alt text**: Bar graphs and immunoblots showing *HvCHLD* expression and *Hv*CHLD protein accumulation in RGT-Planet, *xan-g.clo160*, and *xan-g.clo174* at 16, 24, and 50 DAS. *HvCHLD* transcript accumulation is reduced in *xan-g.clo174*, while *Hv*CHLD protein abundance is reduced in both mutant lines throughout development.

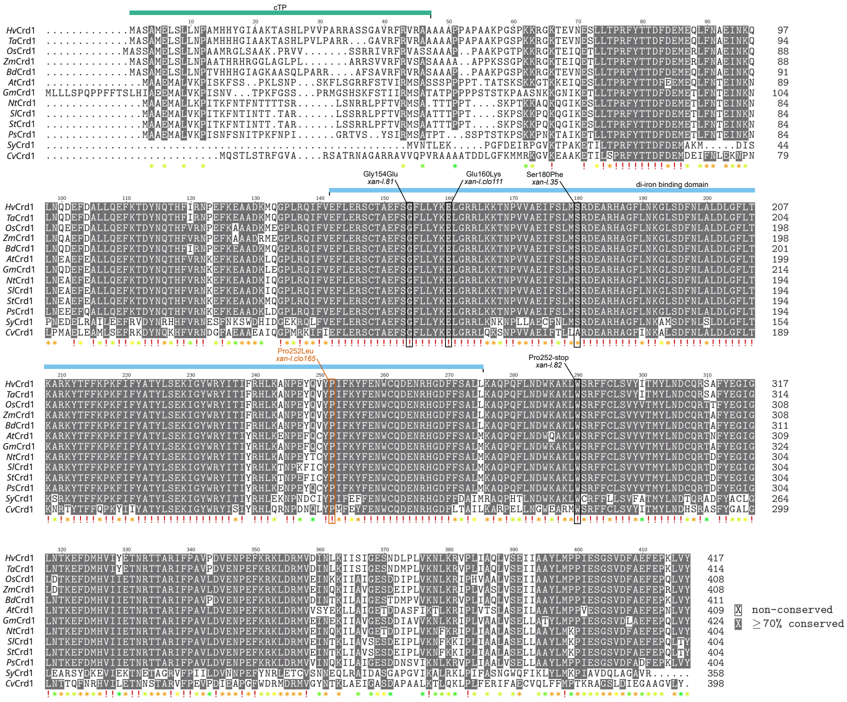


**Figure S5: CRD1 multiple protein sequence analysis (MSA):** *Hordeum vulgare subsp. vulgare* [*Hv* - HORVU.MOREX.r3.3HG0257850]; *Triticum aestivum* [*Ta* - A0A3B6GSE0 (98.6%) ]; *Oryza sativa subsp. japonica* [*Os* - Q9SDJ2 (88%)]; *Zea mais* [*Zm* - K7USR3 (86.6%)]; *Brachypodium distachyon* [*Bd* - I1HEK1 (94.5%)]; *Arabidopsis thaliana* [*At* - Q9M591 (84.1%)]; *Glycine max* [*Gm* - I1N8L0 (79.7%)]; *Nicotiana tabacum* [*Nt* - A0A1S3ZHM0 (84.9%)]; *Solanum lycopersicum* [*Sl* - A0A3Q7IJU8 (83.5%)]; *Solanum tuberosum* [*St* - M1AAS7 (84.1%)]; *Pisum sativum* [*Ps* - A0A9D4XUV2 (83.3%)]; *Synechocystis sp. (strain PCC 6803 / Kazusa)* [*Sy* - P72584 (61.7%)]; *Chlorella vulgaris* [*Cv* - A0A9D4TI34 (59.4%)]. The sequence identity percentage between each protein and *Hv*CRD1 is indicated. The *xan-l.clo165* identified substitution (Pro252Leu) is indicated in orange, while the previously identified mutants *xan-l.35*, *xan-l.81*, *xan-l.82* and *xan-l.clo111* are highlighted in black. The di-iron binding domain (light blue) was annotated on the barley CRD1 sequence based on UniProtKB annotation. The signal peptide (cTP; green) was predicted using TargetP2.0. Protein IDs were obtained from Ensembl Plants for barley and from UniProtKB for the other species. Residues conserved in $\geq$70% of the aligned sequences are shaded in grey.

**Alt text**: Multiple sequence alignment of CRD1 proteins from barley and representative plant, algal, and cyanobacterial species. The *xan-l.clo165* Pro252Leu substitution is located within the conserved di-iron-binding domain and is shown together with previously characterized barley *xan-l* mutations and conserved CRD1 domains.

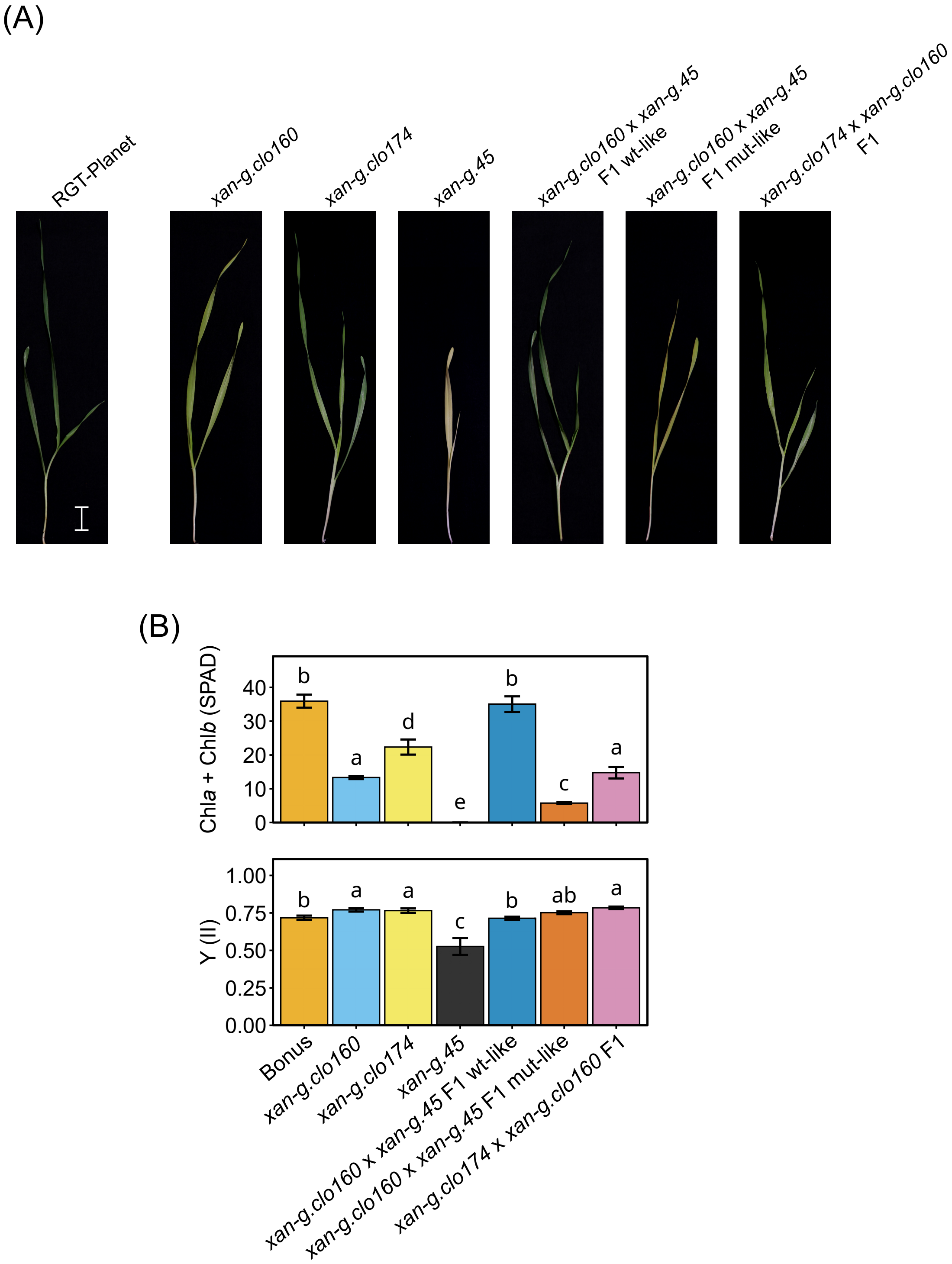


**Figure S6: Allelism test of *xan-g.clo160* and *xan-g.clo174* *HvCHLD* alleles**. **(A)** Visible phenotype of RGT-Planet, *xan-g.clo160*, *xan-g.clo174*, *xan-g.45*, F1 wild-type-like and mutant-like progeny obtained from the cross between *xan-g.clo160* and heterozygous *Xan-g/xan-g.45* plants, and F1 progeny obtained from the cross between *xan-g.clo174* and *xan-g.clo160*. Scale bar = 2 $cm$. **(B)** Total leaf chlorophyll content estimated with a SPAD-500Plus chlorophyll meter and light-adapted effective quantum yield of PSII [Y(II)] measured with a HandyPEA+ fluorometer. – Error bars represent the standard deviation of the mean (n=6). Asterisks indicate significant differences from RGT-Planet according to Student's t test (* $P<0.05$; ** $P<0.01$; *** $P<0.001$; ns $P>0.05$).

**Alt text**: Representative plant phenotypes and graphs of chlorophyll content and PSII operating efficiency from allelism tests involving the *HvCHLD* alleles *xan-g.clo160*, *xan-g.clo174*, and *xan-g.45*. F1 plants carrying two mutant *HvCHLD* alleles display pale-green phenotypes with reduced chlorophyll content and enhanced PSII operating efficiency relative to RGT-Planet.

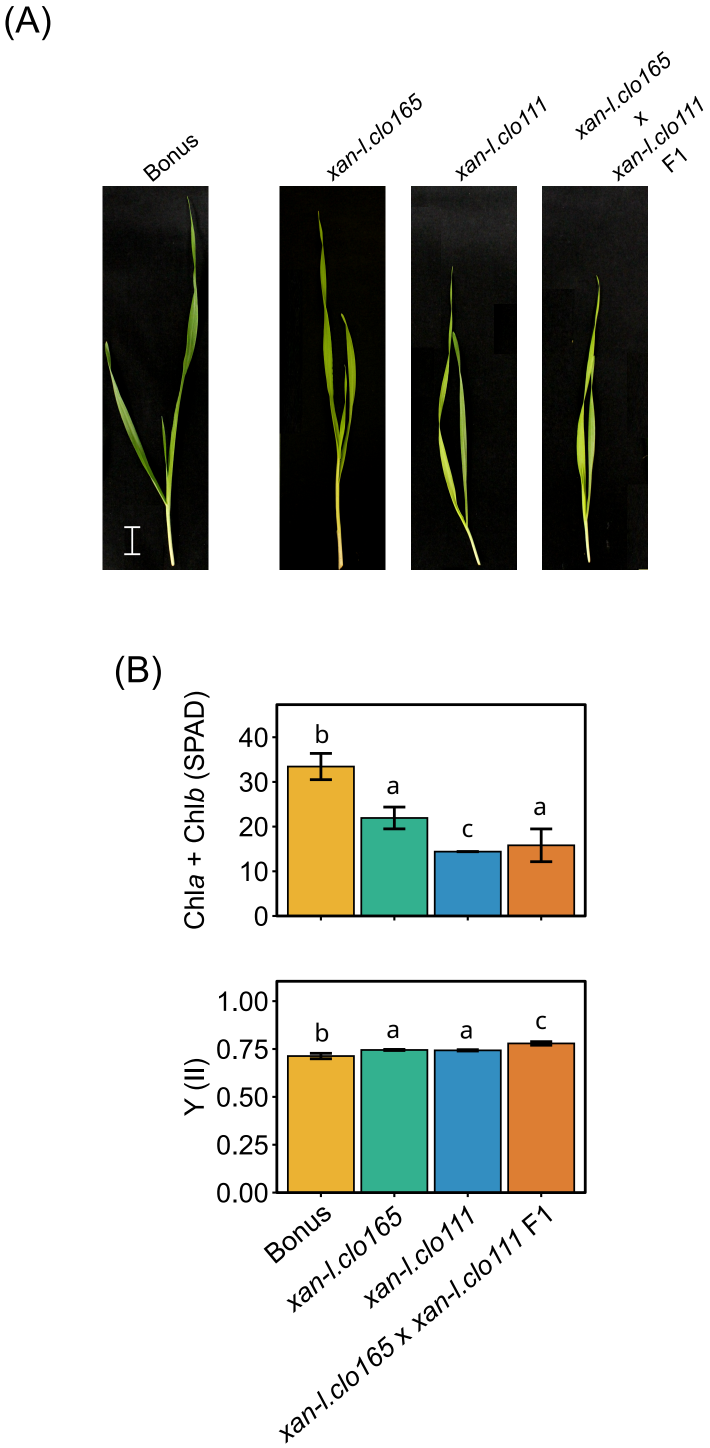



**Figure S7: Allelism test of *xan-l.clo165* and *xan-l.clo111* *HvCRD1* alleles**. **(A)** Visible phenotype of RGT-Planet, *xan-l.clo165*, *xan-l.clo111*, and F1 progeny obtained from the cross between *xan-l.clo165* and *xan-l.clo111*. Scale bar $= 2\ cm$. **(B)** Total leaf chlorophyll content estimated with a SPAD-500Plus chlorophyll meter and light-adapted effective quantum yield of PSII [Y(II)] measured with a HandyPEA+ fluorometer. – Error bars represent the standard deviation of the mean (n=6). Asterisks indicate significant differences from RGT-Planet according to Student's t test (* $P<0.05$; ** $P<0.01$; *** $P<0.001$; ns $P>0.05$).

**Alt text**: Representative plant phenotypes and graphs of chlorophyll content and PSII operating efficiency from the allelism test between the *HvCRD1* alleles *xan-l.clo165* and *xan-l.clo111*. F1 plants carrying both mutant alleles show reduced chlorophyll content and increased PSII operating efficiency compared with RGT-Planet.

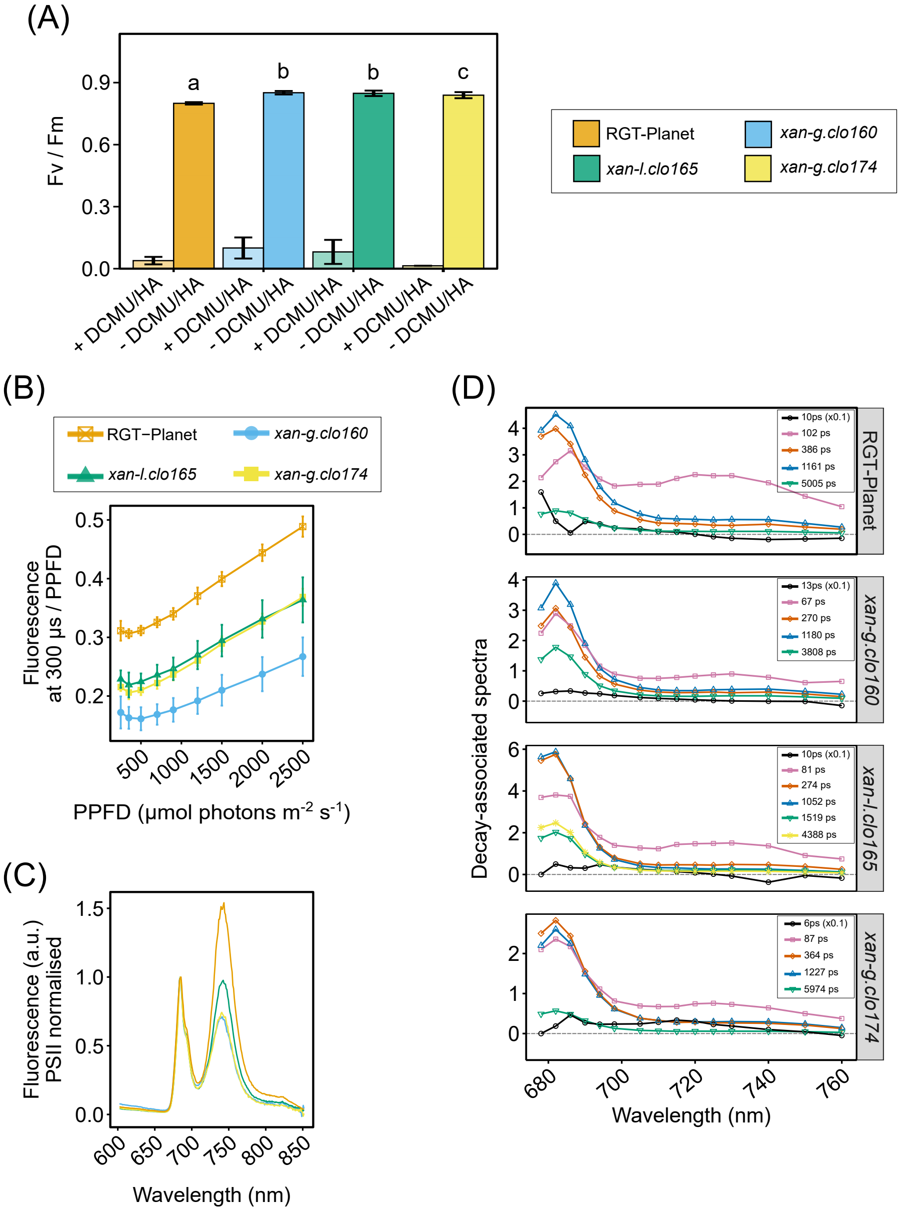



**Figure S8: Time-resolved chlorophyll fluorescence analysis of control and Chlorina leaves**. **(A)** Maximum PSII quantum efficiency (Fv/Fm) before and after infiltration with 3-(3,4-dichlorophenyl)-1,1-dimethylurea (DCMU) and hydroxylamine (HA), confirming efficient inhibition of PSII activity. **(B)** Relationship between normalized OJIP fluorescence at 300 $\mu s$ and incident irradiance. **(C)** Low-temperature (77 $K$) fluorescence emission spectra of isolated thylakoid membranes normalized to the maximum PSII emission peak. **(D)** Decay-associated spectra obtained from global analysis of time-resolved fluorescence decays measured after 664 $nm$ excitation in leaves of RGT-Planet, *xan-g.clo160*, *xan-l.clo165*, and *xan-g.clo174*. Measurements were performed under closed PSII reaction-center conditions. Component lifetimes are indicated in picoseconds (Table 1). Where indicated, fast components were scaled by a factor of 0.1 to facilitate visualization. – Error bars represent the standard deviation of the mean (n=5). Different letters indicate significant differences among genotypes (one-way ANOVA followed by Bonferroni post hoc test, $P<0.05$).

**Alt text**: Multi-panel analysis of photosystem organization in RGT-Planet and Chlorina mutants. Panels show inhibition of PSII activity after DCMU and HA treatment, OJIP fluorescence responses to increasing irradiance, low-temperature fluorescence emission spectra, and decay-associated spectra from time-resolved fluorescence measurements. The analyses reveal reduced photosystem antenna size and altered excitation-energy distribution in the mutants, with the strongest changes in *xan-g.clo160*.

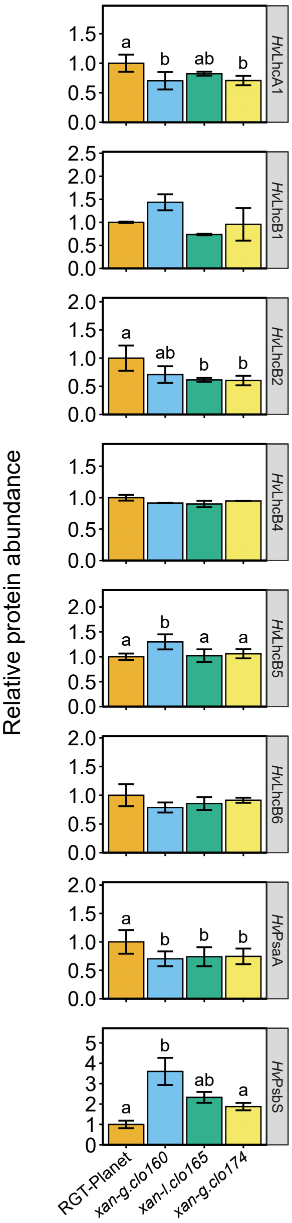


**Figure S9: Quantification of photosynthetic protein accumulation in Chlorina mutants**. Relative abundance of selected PSI and PSII subunits and antenna proteins in RGT-Planet, *xan-g.clo160*, *xan-l.clo165*, and *xan-g.clo174*, determined by immunoblot analysis. For each protein, signal intensities were quantified and normalized to the corresponding RGT-Planet value. Error bars represent the standard deviation of the mean (n=3). Different letters indicate significant differences among genotypes (one-way ANOVA followed by Bonferroni post hoc test, $P<0.05$).

**Alt text**: Bar graphs showing the relative abundance of PSI and PSII core subunits, light-harvesting proteins, and photoprotective proteins in RGT-Planet and Chlorina mutants, quantified from immunoblots. The mutants show reduced *Hv*LhcB2 and PSI-associated protein abundance and increased relative *Hv*PsbS accumulation, together with additional allele-specific changes in antenna proteins.

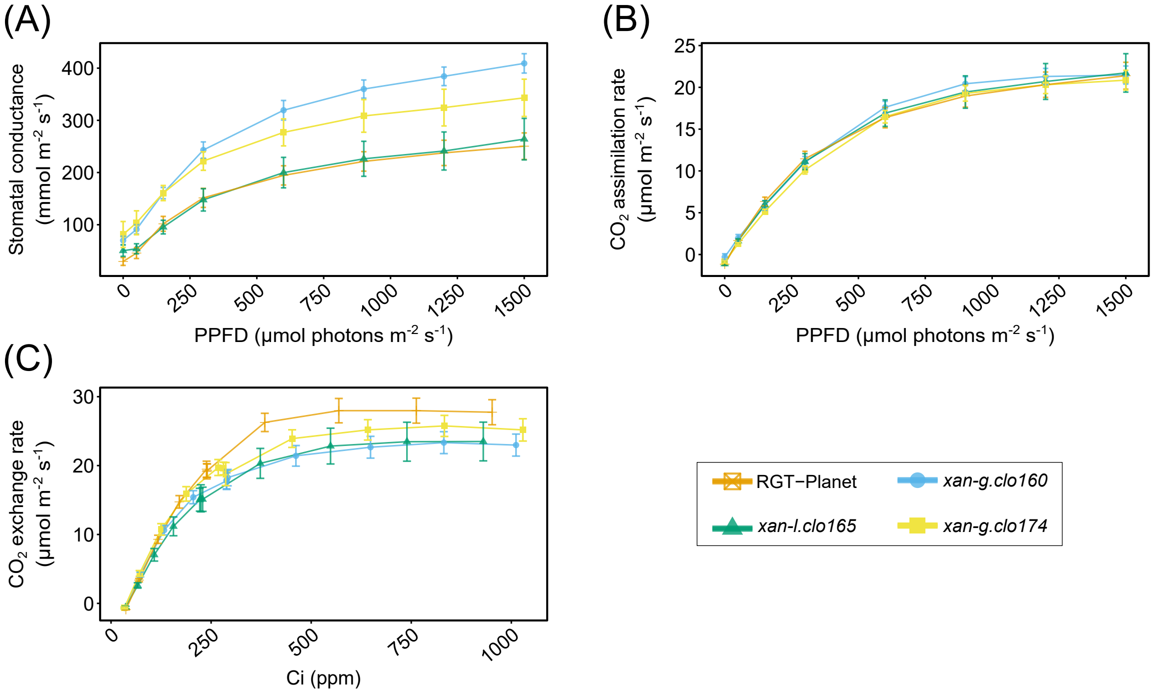



**Figure S10: Leaf-level gas-exchange responses measured with the LI-6800 system**. Light-response and $CO_2$response curves of RGT-Planet, *xan-g.clo160*, *xan-l.clo165*, and *xan-g.clo174* leaves measured with a LI-6800 portable photosynthesis system. **(A)** Stomatal conductance as a function of increasing photosynthetic photon flux density ($\mu mol\ photons\ m^{-2}\ s^{-1}$; PPFD). **(B)** Net $CO_2$ assimilation rate as a function of increasing PPFD. Leaves were exposed to 0, 50, 150, 300, 600, 900, 1200 and 1500 $\mu mol\ photons\ m^{-2}\ s^{-1}$, with 10–15 $min$ of stabilization at each step. **(C)** Net $CO_2$ assimilation rate as a function of $CO_2$ concentration ($ppm$; Ci). $CO_2$-response curves were measured at genotype-specific saturating irradiance, determined from the light-response curves, using $CO_2$ concentrations of 400, 300, 200, 100, 30, 400, 600, 800, 1000 and 1200 $ppm$, with 45–90 $s$ of stabilization at each step. Error bars represent the standard deviation of the mean (n=8).

**Alt text**: Light- and carbon-dioxide-response curves showing leaf-level stomatal conductance and net carbon dioxide assimilation in RGT-Planet and three Chlorina mutants. *xan-g.clo160* and *xan-g.clo174* show increased stomatal conductance with increasing irradiance, while all mutants maintain carbon assimilation close to the control under saturating light but show a reduced assimilation response to increasing carbon dioxide availability.
